# Gain–drive compensation determines release strategies across synaptic and endocrine systems

**DOI:** 10.64898/2026.12.18.775355

**Authors:** Olga K. Dudko

## Abstract

Neurotransmitter and hormone release range from millisecond bursts to sustained secretion and serve widely disparate physiological demands. Here, these distinct release strategies are shown to arise from a single principle of gain–drive compensation: the intrinsic responsiveness of the molecular release machinery is balanced by the calcium signal that activates it. A statistical-mechanical theory identifies an intrinsic fusion gain and an exact reciprocity: at a fixed release fraction, gain and required calcium drive are exactly reciprocal. A single gain coordinate, derived independently of any biological classification, separates all 20 systems with the requisite published measurements into three non-overlapping functional classes: fast central synapses, tonic and sensory synapses, and endocrine cells. The predicted reciprocity holds to within 3% for central values from four independent tests spanning development, protein knockdown and mutation, with no adjustable parameters. The stochastic nature of calcium delivery extends the same reciprocity to a gain–averaging trade-off: high-gain fast central synapses can reach a given release level with less statistical averaging, whereas low-gain endocrine systems can suppress fluctuations through stronger averaging. Through gain–drive compensation, the same molecular property that sets the calcium cost of release also constrains statistical averaging of calcium fluctuations, linking molecular sensitivity to precision in biological signaling.

## Intrinsic degrees of freedom within universal kinetics

Biological signaling must be fast enough to trigger escape from a predator, yet persistent enough to maintain metabolic homeostasis. Neural communication requires neurotransmitter release within milliseconds, whereas endocrine regulation involves hormone secretion sustained over minutes or hours. Yet both signals are released through the same physical process: calcium-triggered fusion of membrane-bound vesicles containing signaling molecules. Classic experiments established the quantal nature and calcium dependence of transmitter release [1, 2] and the corresponding stimulus–secretion coupling and discrete exocytotic events in endocrine cells [3, 4]. How can the same physical process be systematically matched to physiological demands that differ by orders of magnitude in time?

The broad range of rates is not, by itself, surprising: activated processes can be accelerated or slowed by changing their energy landscape. Far less expected, in either physics or biology, is the systematic matching of two distinct control elements—the intrinsic sensitivity of the fusion machinery and the calcium signal that drives it—across facets of organismal function as different as rapid neural communication, sensory signaling, and long-term hormonal regulation.

At a release-ready vesicle, calcium binds to sensor proteins and activates the fusion machinery [5]. Central to this machinery are SNAREs, protein complexes that pull the two membranes into close contact and provide the mechanical work for fusion [6]. In the statistical-mechanical description used here, fusion requires *N* independent effective SNARE assemblies, each comprising one or several cooperatively acting SNARE complexes, to complete their calcium-triggered conformational transitions. Each transition is an activated process on a free-energy landscape [7, 8]. The thermodynamic driving force supplied by calcium is its chemical potential, whose calcium-dependent contribution is logarithmic in calcium activity. Thus the natural calcium-bias coordinate is *f* = ln(*C/C*_ref_ ), where *C*_ref_ is a common reference calcium concentration. To accelerate fusion by orders of magnitude, calcium must substantially lower the barrier that suppresses fusion at rest. Increasing *f* tilts the landscape, bringing the minimum and the barrier toward one another. Thermal fluctuations enable fusion before the two merge.

At *C*_ref_, the free-energy landscape is characterized by two intrinsic quantities: the activation-barrier height *G*_0_ in units of *k*_B_*T*, and the effective barrier width *n*_0_ along the calcium-coupled reaction coordinate, which quantifies its coupling to the calcium bias. In a microscopic binding picture, *n*_0_ corresponds to an effective number of calcium ions contributing at the transition state. These parameters set the instability scale *f*_crit_. For the smooth free-energy landscapes expected for molecular conformational transitions, a nondegenerate merger of a metastable minimum with its neighboring barrier is a saddle-node instability. In the present parameterization, the critical calcium bias and corresponding calcium concentration are (Supplementary Note 1)

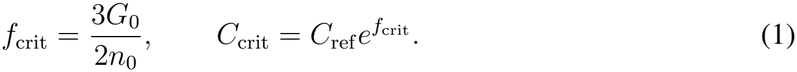

Near the saddle-node instability, the local scaling is universal: the barrier width vanishes as (1 *− f/f*_crit_)^1*/*2^, while its height vanishes as (1 *− f/f*_crit_)^3*/*2^ [9–12]. Kramers theory of overdamped activated escape links the barrier in the free-energy landscape *G*(*x*; *f* ) to the transition rate [13]: 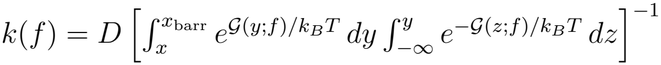. The resulting *N* -assembly fusion kinetics give the peak release-rate law

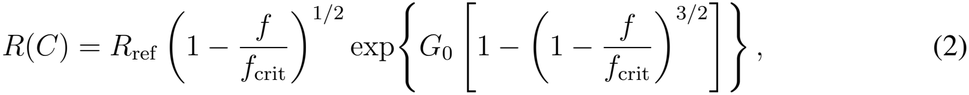

Here *R*_ref_ *≡ R*(*C*_ref_ ) sets the overall rate scale (Supplementary Note 1). Equation (2) separates the universal functional form imposed by the saddle-node instability from the preparation-specific scales *G*_0_, *n*_0_, and *R*_ref_ . For all 20 published systems with measurements spanning a sufficiently broad calcium range, this single three-parameter equation quantitatively describes release kinetics across central synapses, sensory terminals and endocrine cells [14–31] (Fig. 1a and Extended Data Fig. 1). The peak release rate in Eq. (2) is a collective output of the readily releasable pool: it reflects both how many vesicles are poised for release and how rapidly each vesicle fuses. An independent measurement of the pool size *N*_ves_ separates these contributions and exposes the per-vesicle release rate (Methods and Supplementary Table 1):

**Figure 1:**
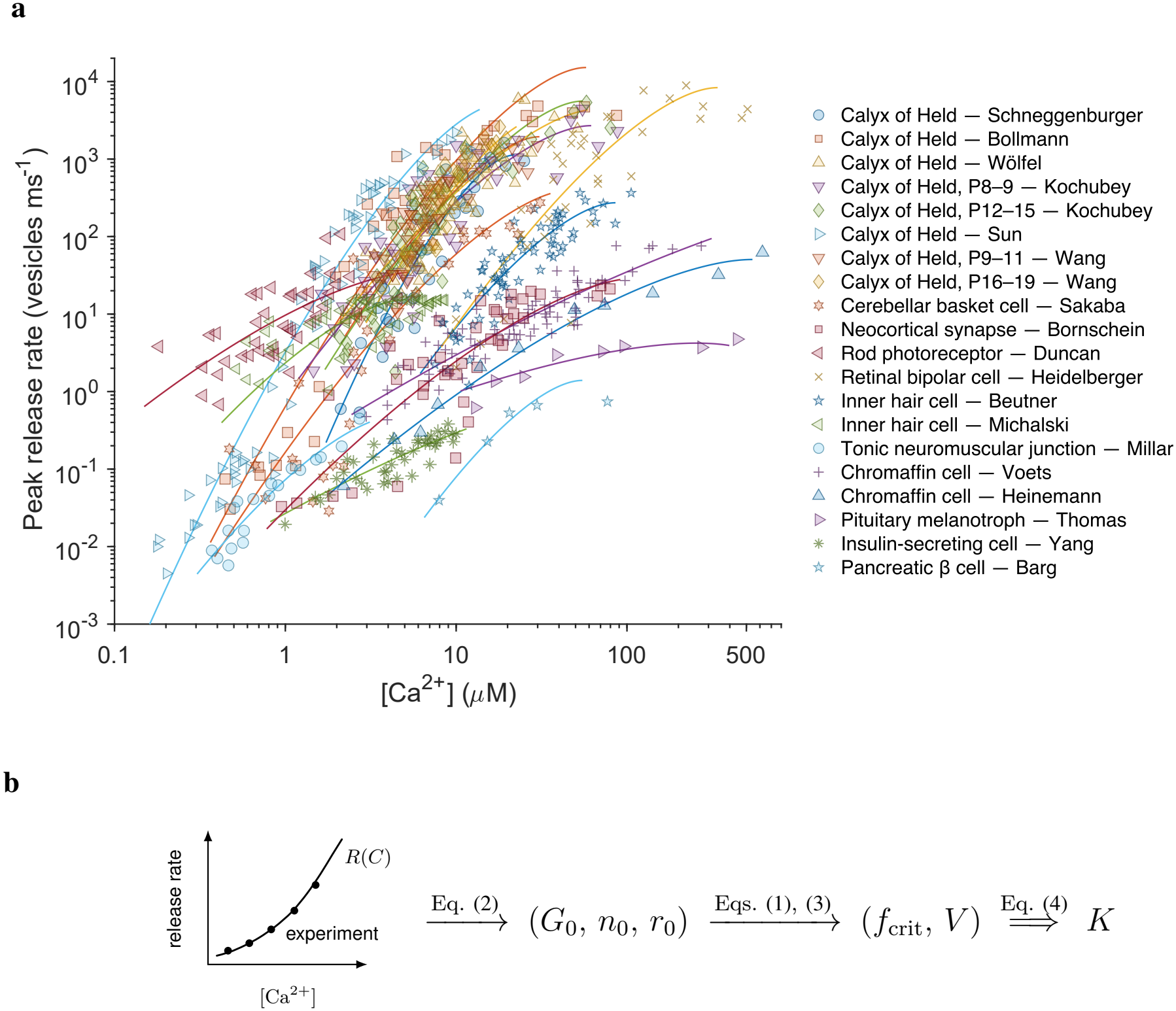
Experimental release kinetics determine intrinsic fusion gain. **a**, Release-rate measurements versus calcium for the 20 published synaptic and endocrine systems. Solid curves are independent three-parameter fits of Eq. (2). **b**, Intrinsic fusion gain from measured release kinetics. Experimental measurements of peak release rate as a function of calcium concentration are fit by Eq. (2), yielding the barrier height *G*_0_, effective barrier width *n*_0_, and rate scale *R*_ref_ . Combining *R*_ref_ with an independent experimental estimate of the readily releasable pool size *N*_ves_ gives the per-vesicle reference rate *r*_0_. These quantities determine the instability scale *f*_crit_ and the intrinsic fusion capacity *V*, which together with *G*_0_ determines the intrinsic fusion gain *K* through Eq. (4).

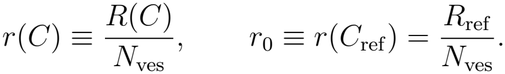

The saddle-node scaling underlying Eq. (2) gives the residual barrier at calcium drive *f* as

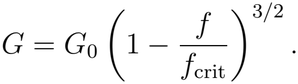

In terms of *G*, the per-vesicle rate takes the form

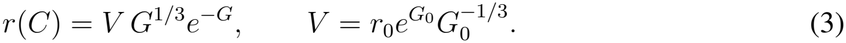

Equation (3) separates instantaneous activation state from intrinsic kinetics: all dependence on the residual barrier *G* is contained in the common factor *G*^1*/*3^*e*^*−G*^. In activated-rate language, *V* (with units of inverse time) is the barrier-independent kinetic prefactor, setting the intrinsic attempt-rate scale of the fusion machinery. Molecularly, *V* measures how rapidly the SNARE assemblies sample configurations that can advance fusion when systems are compared at the same residual barrier. Thus, at the same residual barrier *G*, two systems differ in per-vesicle fusion rate only through *V* . We therefore refer to *V* as the intrinsic fusion capacity. Comparing systems at the same residual barrier isolates their intrinsic kinetic differences. The same calcium concentration, by contrast, can place different systems at different residual barriers, conflating intrinsic kinetics with calcium sensitivity. Calcium concentration itself is therefore not an intrinsic coordinate for comparing fusion kinetics.

A complementary exact factorization isolates the calcium-independent part of the response:

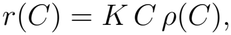

where 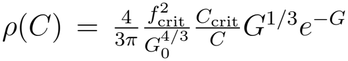 is the dimensionless nonlinear response of the free-energy landscape to calcium (Supplementary Note 2). This nonlinearity arises because increasing calcium availability preferentially stabilizes configurations of the fusion machinery in which more calcium ions are bound [Eq. (S1)]. The remaining, calcium-independent coefficient is

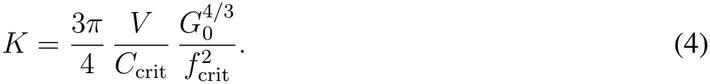

The calcium-independent coefficient *K* is the intrinsic fusion gain, the kinetic factor converting effective calcium drive into fusion rate. Its role is analogous to a mobility or conductance in transport theory and reminiscent of Onsager’s flux–force structure [32]. Figure 1b shows how measured release kinetics and the independently measured vesicle-pool size determine *K* without an additional fit (Methods and Supplementary Table 1).

## An intrinsic state space for secretory function

The quantities *f*_crit_ and *V* provide complementary intrinsic scales: how far calcium must drive the landscape to eliminate the barrier, and how rapidly the fusion machinery operates at a given residual barrier. The pair (*f*_crit_, ln *V* ) thus defines an intrinsic state space for release. Clearly, the resting barrier height *G*_0_ alone cannot organize secretory function: landscapes with the same barrier height can have very different calcium coupling and hence very different evoked release rates.

Remarkably, the 20 systems resolve into three non-overlapping bands in the intrinsic state space (*f*_crit_, ln *V* ), although physiological class enters neither coordinate (Fig. 2). Fast central synapses occupy the upper band, tonic and sensory synapses the middle band, and endocrine cells the lower band. The coordinates describe the intrinsic fusion physics of a release-ready vesicle, yet the three classes distinguish physiological function at the level of entire secretory systems. The separation therefore shows that system-level physiological function is already encoded in the microscopic landscape and kinetics of the fusion machinery. The three-band organization remains evident even after propagation of correlated parameter uncertainties (Extended Data Fig. 2, Methods and Supplementary Note 3).

**Figure 2:**
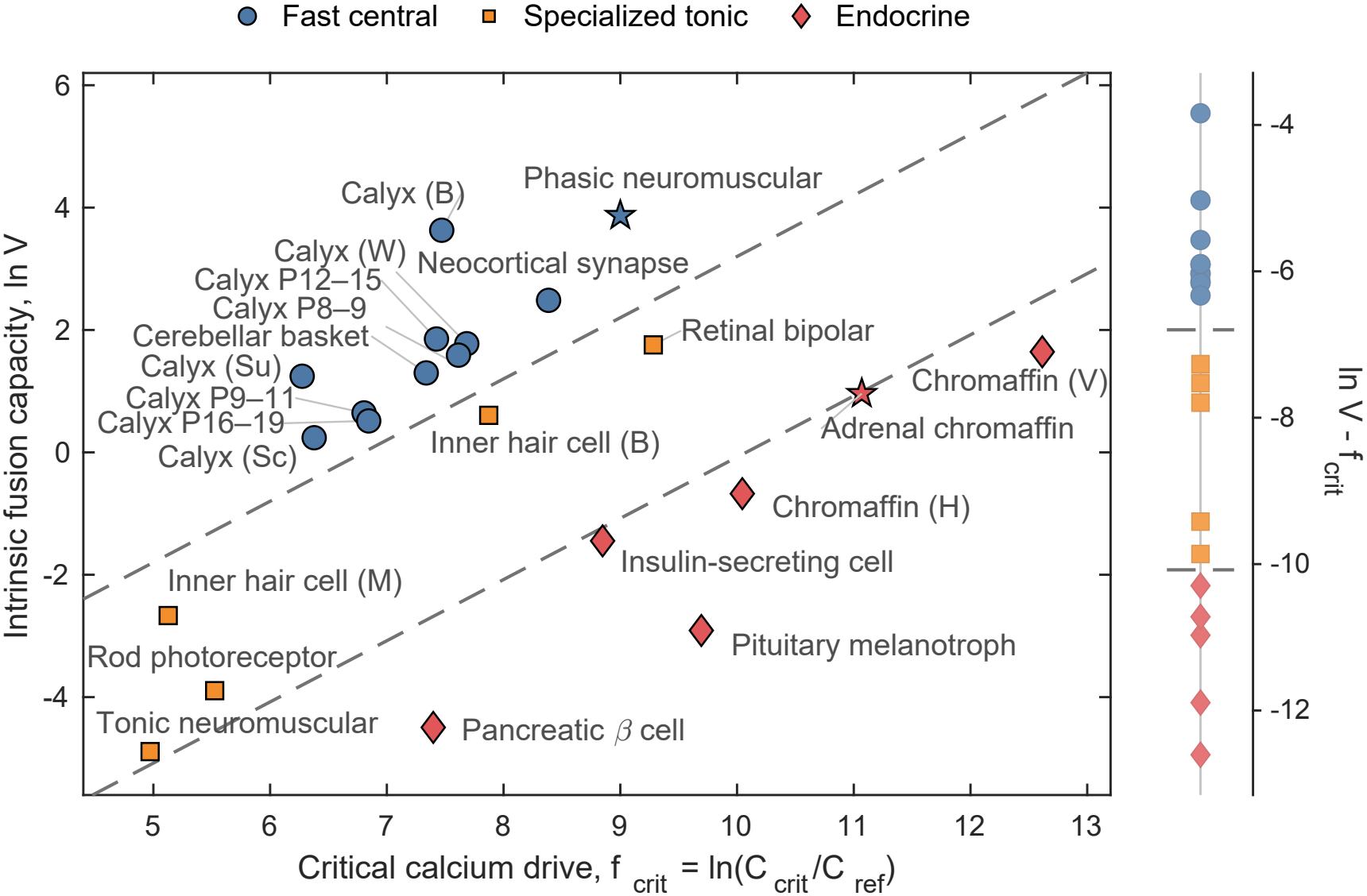
An intrinsic state space resolves three biologically distinct functional classes. The theory-derived coordinates *f*_crit_ and ln *V* separate fast central synapses, tonic and sensory synapses, and endocrine cells into non-overlapping regions; colors and marker shapes denote physiological class and do not enter either coordinate. Dashed lines have the slope predicted by the theory [Eq. (5), ln *V − f*_crit_ = const] and are drawn in the gaps between the three non-overlapping bands. The diagonal combination ln *V − f*_crit_, corresponding to the capacity–drive factor 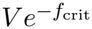 in Eq. (5), already separates the 20 fitted systems into fast central, tonic and sensory, and endocrine classes without overlap. Pentagrams denote two preparations for which the data constrain an extended range of possible coordinates rather than a unique point; both nevertheless fall in the physiologically correct regions. The corresponding uncertainty-aware state space is shown in Extended Data Fig. 2. P, postnatal day; WT, wild type.

Two systems not used to determine the band boundaries offer an independent test (pentagrams, Fig. 2). The phasic neuromuscular system lands in the fast-central band, whereas the adrenal chromaffin system lands in the endocrine band. Although these data constrain one-sided profiles rather than unique best-fit points, both profiles extend away from the neighboring boundaries and farther into the bands appropriate to their physiology (Extended Data Fig. 2 and Supplementary Note 3).

The bands are diagonal: larger critical calcium drive *f*_crit_ is systematically paired with larger intrinsic fusion capacity *V* . The same diagonal combination appears in the intrinsic fusion gain *K*. Indeed, using 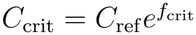. (4) becomes

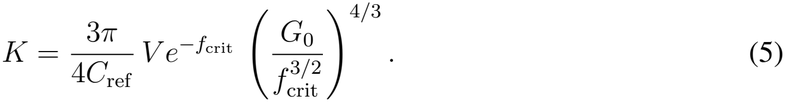

Taking the logarithm of Eq. (5) separates the capacity–drive balance from the landscape-shape contribution and exposes the state-space geometry directly:

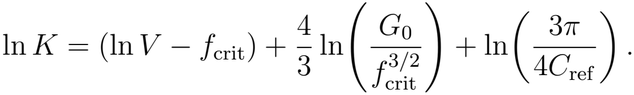

The leading term, ln *V − f*_crit_, defines a direction normal to the slope-one band boundaries, independently of how the biological systems populate the state space. Remarkably, this single coordinate already separates all 20 systems into their three functional classes (right-hand strip, Fig. 2). The second term accounts for landscape shape: 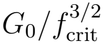 sets the residual barrier height at a given distance from the instability. The final term ensures that *K* is independent of the reference calcium concentration (Supplementary Note 2). The diagonal ordering in Fig. 2 therefore ranks secretory systems by the balance between fusion capacity and calcium drive.

## Intrinsic gain is compensated physiologically

To understand what this intrinsic gain means physiologically, its consequences must be considered under the time-dependent calcium signals that drive secretion in real biological settings.

For an arbitrary local calcium waveform *C*(*t*), integrating *r*(*C*) = *K Cρ*(*C*) gives

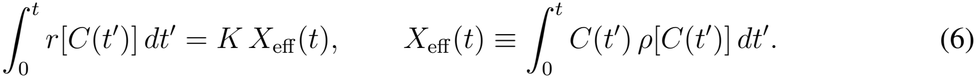

Equation (6) makes the gain–drive structure explicit: the calcium history supplies the time-dependent drive *X*_eff_, shaped by the landscape response *ρ*(*C*), while *K* measures how efficiently the fusion machinery converts that drive into progress toward fusion; the dynamics depend on their product *KX*_eff_.

For *N* independent assemblies, elementary order statistics gives the transition rate of each assembly as *r*(*C*)*/ϕ*_*N*_, where *ϕ*_*N*_ = (1 *−* 1*/N* )^*N−*1^ (Supplementary Note 4). A transition with integrated rate *A* is completed with probability 1 *− e*^*−A*^. Since fusion requires all *N* transitions, the released fraction is

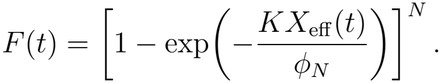

Releasing a specified fraction *F* = *q* requires

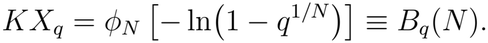

The dimensionless threshold *B*_*q*_(*N* ) contains no system-specific quantity at fixed *q* and *N* . Gain and effective calcium drive must therefore compensate each other exactly. For two conditions *i* and *j* matched at a common released fraction *q*,

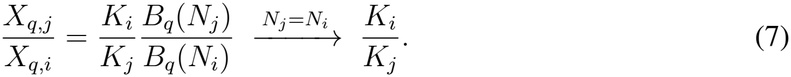

For unchanged *N*, gain and drive are exactly reciprocal. Changes in fusion stoichiometry introduce the correction *B*_*q*_(*N*_*j*_)*/B*_*q*_(*N*_*i*_), which remains close to unity for the modest variations in *N* relevant to biological systems (Supplementary Note 4). This exact gain–drive relation is the compensation law.

Equation (7) yields a parameter-free prediction: the intrinsic fusion gain ratio *K*_*i*_*/K*_*j*_, extracted from release kinetics, predicts the ratio of calcium requirements *X*_*q,j*_*/X*_*q,i*_, probed in an independent experiment. Although the effective calcium drive depends on the local calcium waveform and the nonlinear response of the fusion machinery, matched perturbations allow its relative changes to be probed without reconstructing either. For example, calcium charge, which accounts for both the magnitude and duration of calcium entry, provides an independent measure of relative calcium requirements when its conversion to effective drive is preserved between conditions (Supplementary Note 4). Four mechanistically distinct perturbations provide independent tests, spanning developmental maturation of a central synapse [17], loss of a presynaptic release protein (Mover) [33], reduced calcium affinity of the fast release sensor synaptotagmin-1 (R233Q) [34], and mutation of the auditory calcium sensor otoferlin (C2C domain) [30]. Together, the four tests span central synaptic, sensory, and endocrine secretion. Across more than a sixfold range in relative calcium requirement, every experimental central value lies within 3% of the parameter-free prediction (Fig. 3), with no scale factor fitted to the comparison.

**Figure 3:**
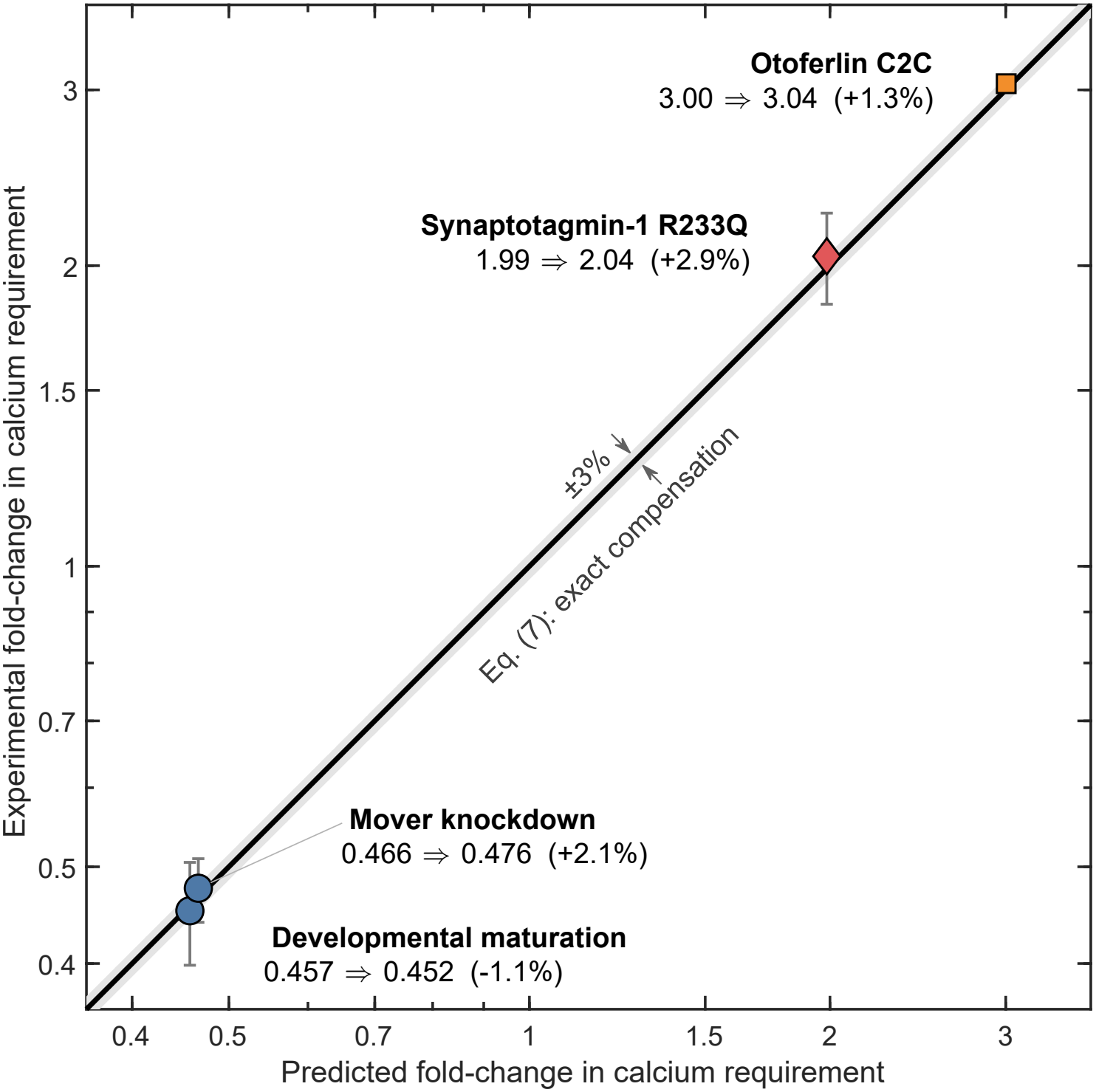
Gain–drive compensation. Predicted versus independently determined experimental fold changes in calcium requirement for four matched perturbations; all four central values lie within *±*3% of exact reciprocal compensation. The solid line is the parameter-free prediction of Eq. (7); the light gray band marks *±*3% deviation. The four tests cover developmental maturation, presynaptic protein knockdown, and mutations of two distinct calcium sensors [17, 30, 33, 34], and span more than a sixfold range in calcium requirement. Annotations give prediction *→* experiment and the percent deviation; whiskers denote perturbation-specific uncertainty ranges or matched-release ranges defined in Methods. The four comparisons test the predicted reciprocity with no adjustable scale factor (see Supplementary Note 4 for the basis of each comparison).

The same intrinsic gain that orders secretory systems in state space therefore sets the calcium cost of release: increasing *K* reduces, in exact reciprocal proportion, the effective calcium drive required to produce the same secretory output.

## Gain and averaging

High intrinsic gain reduces the calcium drive required for release [Eq. (7)]. Yet calcium reaches the fusion machinery through nearby channels whose stochastic opening and closing produce different calcium signals from trial to trial, even under identical membrane-voltage waveforms. How does reducing the drive required for release affect the statistical averaging of these fluctuations?

For repeated events, let the accumulated effective drive *X ≡ X*_eff_ fluctuate about the matched value ⟨*X*⟩ = *X*_*q*_. The first two moments of *X* admit an exact decomposition into an effective number of averaged contributions and their noise-weighted characteristic magnitude:

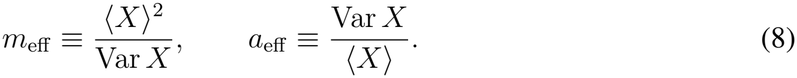

The first quantity is the inverse squared coefficient of variation of the effective calcium drive and measures the effective number of statistically independent contributions being averaged, whereas *a*_eff_ characterizes their noise-weighted magnitude and has the same units as *X* (calcium concentration *×* time). A simple Bernoulli example makes these quantities concrete. If *N*_ch_ identical independent calcium channels each contribute an effective drive *x* when open, with opening probability *p*, then *m*_eff_ = *N*_ch_*p/*(1 *− p*) and *a*_eff_ = (1 *− p*)*x* (Supplementary Note 5). In the low-opening-probability limit, *m*_eff_ *≃ N*_ch_*p* is therefore the mean number of contributing channel-opening events, while *a*_eff_ *≃ x* is the effective drive supplied by one event. More generally, channel number, opening probability, coupling geometry, unequal contribution amplitudes and correlations jointly determine

*m*_eff_ and *a*_eff_, precluding a simple identification of *m*_eff_ with a literal channel number or event count. The definitions above nevertheless remain valid.

Since ⟨*X*⟩ = *m*_eff_ *a*_eff_, the compensation law in Eq. (7) gives

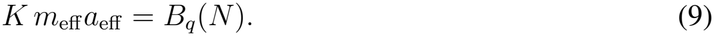

Equation (9) extends gain–drive compensation from the mean calcium requirement to the statistics of calcium input. Gain and averaging are exactly reciprocal at fixed *a*_eff_ and *N* . Under these conditions, a high-gain system reaches the same secretory output with fewer effective calcium contributions and hence less averaging, whereas a low-gain system must accumulate more contributions and averages their fluctuations more strongly. This relation follows from the requirement to reach the same secretory output, without invoking an additional optimization principle.

More generally, for two conditions *i* and *j* matched at a common released fraction *q*,

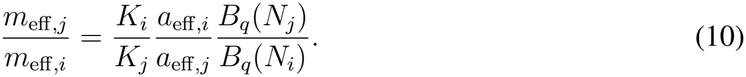

For perturbations of the fusion machinery that leave the characteristic calcium contribution *a*_eff_ and fusion stoichiometry *N* unchanged, the averaging ratio is fixed entirely by the independently determined gain ratio, *m*_eff,*j*_*/m*_eff,*i*_ = *K*_*i*_*/K*_*j*_. When either quantity changes, Eq. (10) remains valid and accounts explicitly for these changes.

The focus here is on fluctuations in release that originate in the stochastic delivery of calcium, rather than in the stochasticity of fusion at a given calcium input. The expression for the released fraction *F* (*t*) depends on *X* through *KX*. Linearizing it about the matched point 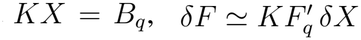, where 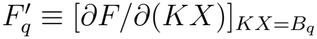, gives

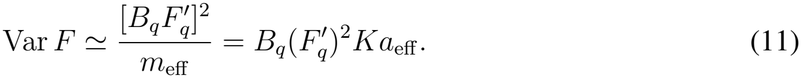

Equation (11) therefore predicts the precision, or event-to-event reproducibility, of secretory output: since its first form gives Var *F* 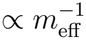 at fixed *q* and *N*, increasing *m*_eff_ suppresses fluctuations in the released fraction. Intrinsic gain arises naturally through the matched-release condition *KX* = *B*_*q*_: increasing *K* reduces the effective calcium drive that must be accumulated to reach the same release level. At fixed *a*_eff_ and *N*, increasing *K* lowers the calcium cost of release but reduces *m*_eff_ in exact reciprocal proportion.

The gain–averaging relation in Eq. (9) suggests a further physiological significance of the state-space ordering in Fig. 2. Fast central synapses must generate substantial release within the brief calcium transient of an action potential; their high intrinsic gain minimizes the effective calcium drive that must accumulate, even though this leaves less opportunity for statistical averaging of calcium-input fluctuations. Endocrine systems, by contrast, are adapted for prolonged secretion in the service of homeostatic regulation. Their lower intrinsic gain requires greater accumulated drive, which can be assembled from more calcium-delivery events and thereby permits stronger averaging of stochastic input. Tonic and sensory systems occupy the intermediate band rather than a simple point on a fast-to-slow axis, consistent with release strategies that combine rapid responsiveness with sustained signaling. The intrinsic gain is therefore organized across secretory systems in a manner that appears matched not only to their calcium demand, but also to the temporal and statistical requirements of their physiological function.

With available measurements, a key component of this prediction can already be tested independently: the statistical mechanism underlying Eq. (9). Burke et al. [35], in a study addressing a different problem of how presynaptic neuromodulators alter calcium-channel function, used optical fluctuation analysis to distinguish three microscopic routes to reduced calcium input: fewer available channels (conotoxin), a smaller calcium contribution per opening (low extracellular calcium and baclofen), and a lower opening probability (dopamine D1 receptor activation). Re-expressed in the present framework, the measurements follow the predicted route-specific statistical relations without fitting any parameters to Fig. 4. Dopamine D1 receptor activation, conotoxin and baclofen produce similar reductions in mean calcium input yet span a fivefold range in statistical averaging. Thus the mean calcium signal alone does not determine the amount of averaging; how that signal is microscopically assembled does. The measurements therefore provide an independent experimental validation of the statistical mechanism underlying the gain–averaging relation.

**Figure 4:**
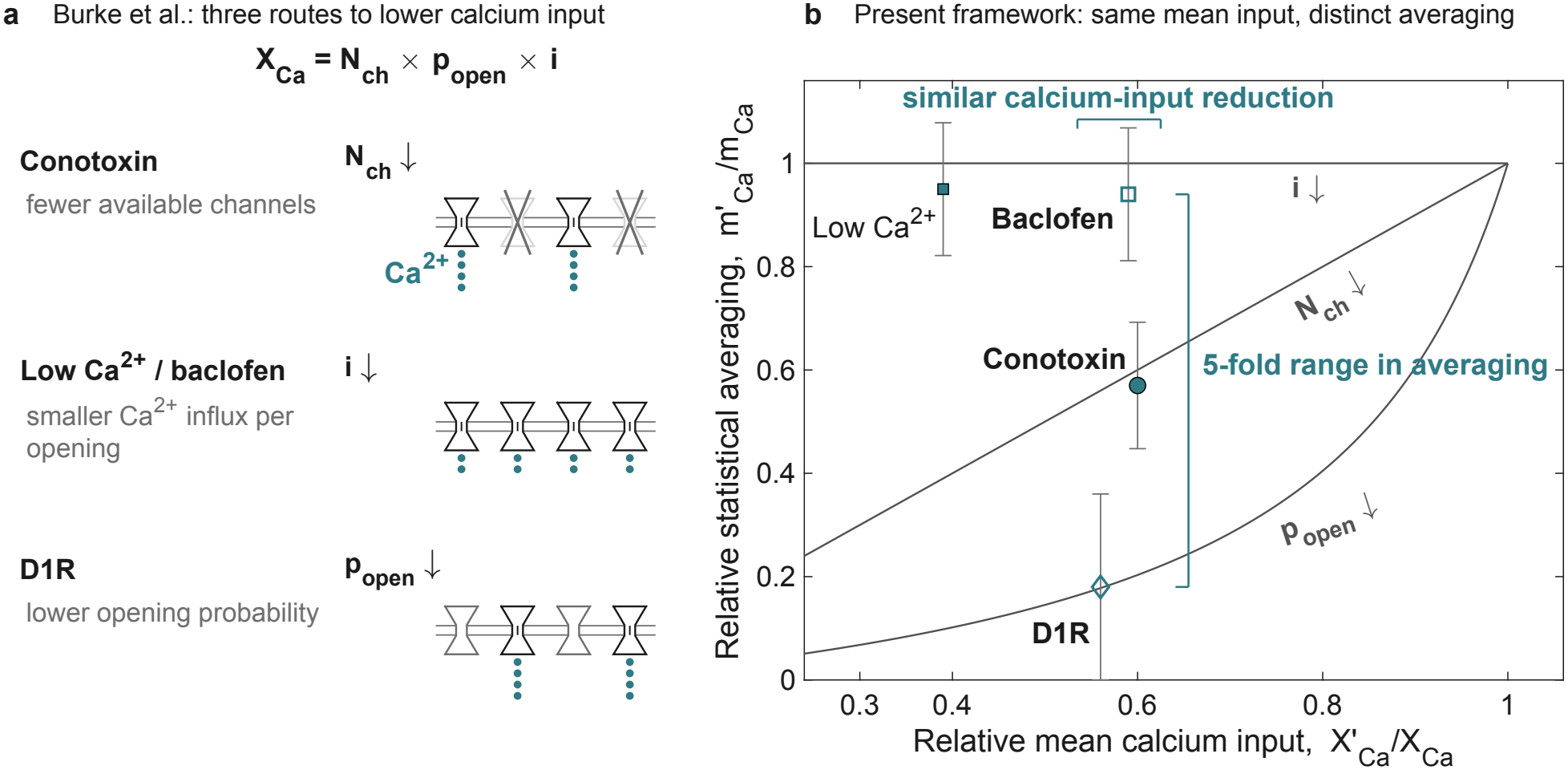
Calcium-input fluctuations validate the statistical mechanism underlying gain–averaging. The factorization *X* = *ma* entering the gain–averaging relation in Eq. (9), which separates mean calcium input into contribution scale and statistical averaging of the contributors, is tested using optical fluctuation measurements from Burke et al. [35], whose study addressed a different problem of how presynaptic neuromodulators alter calcium-channel function. **a**, Three microscopic routes to reduced calcium input in Ref. [35]: fewer available channels, *N*_ch_ *↓*; a smaller calcium contribution per opening, *i ↓*; or a lower opening probability, *p*_open_ *↓*. **b**, Re-expressed in the present framework, each perturbation follows the corresponding theoretical relation: conotoxin falls on the *N*_ch_ *↓* prediction 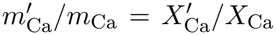; low extracellular calcium and baclofen lie near the *i ↓* prediction 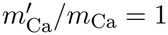; and D1R lies on the *p*_open_ *↓* relation obtained using the control-condition *p*_open_ inferred from the D1R measurements in Ref. [35]. D1R, conotoxin and baclofen reduce the mean calcium input to nearly the same level, yet span a fivefold range in statistical averaging. Vertical whiskers denote 95% confidence intervals calculated from the reported SEM and sample size. 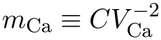.

A direct test of Eq. (10) requires measuring intrinsic release kinetics and trial-to-trial fluctuations of local calcium in the same matched perturbation at a common released fraction. The former determines *K* and *ρ*(*C*), while applying Eq. (6) to the individual calcium waveforms determines the distribution of effective drives and hence *m*_eff_ and *a*_eff_ . The experimental ingredients are already largely in place: inner hair cells combine calcium-uncaging measurements [20, 30], molecular perturbations of the fusion sensor [30], and optical fluctuation measurements at individual active zones [36]. Analogous measurements have been established in neocortical boutons [26, 35]. The otoferlin C2C perturbation gives an especially sharp numerical prediction: if *a*_eff_ and *N* are unchanged, the mutant must exhibit threefold greater statistical averaging than WT at the same released fraction, as predicted independently by the gain ratio in Fig. 3.

Such a test would distinguish two possibilities with different biological implications. If the fusion machinery behaves as an intrinsic response element, changes in channel number, opening probability, or channel–vesicle arrangement affect the calcium-input statistics through *m*_eff_ and *a*_eff_, while *K* characterizes the molecular response. Alternatively, the local state of the release site may alter how the fusion machinery itself responds to calcium. Agreement with Eq. (10) would support the first picture, in which intrinsic fusion gain and calcium-input statistics account quantitatively for release precision. A systematic departure would expose an additional coupling between the local calcium environment and the state of the fusion machinery.

### Outlook

Across synaptic, sensory, and endocrine release systems, the theory developed here defines the intrinsic state space and exact gain–drive relations. The biological systems determine how this state space is populated and how these relations are realized. All 20 published systems with the requisite release-rate and vesicle-pool measurements fall into three non-overlapping functional bands (Fig. 2), and the coordinate separating these bands is the same one that sets intrinsic fusion gain. Intrinsic fusion gain, in turn, sets the calcium cost of release [Eq. (7); Fig. 3] and constrains the statistical averaging of stochastic calcium inputs [Eq. (9); Fig. 4]. The resulting picture is that fusion kinetics, calcium demand, and statistical averaging are not independent features, but linked consequences of the same gain–drive balance.

These results change what can be asked of experiments. Release systems that operate on vastly different time scales and serve very different physiological functions can now be directly compared in the same intrinsic coordinates, and the consequences of perturbations can be predicted, quantitatively. Measurements of molecular fusion kinetics can determine the calcium drive required for a specified output and, together with the statistics of calcium input, how strongly stochastic fluctuations are averaged and therefore suppressed. Conversely, physiological demands constrain which molecular fusion properties are compatible with a given functional role. The framework therefore brings release systems spanning rapid central neurotransmission, sensory signaling, and endocrine hormone release into a common predictive problem: why a system has a particular functional phenotype, how a perturbation shifts its intrinsic state, and what molecular changes would move it toward a different release strategy.

## Methods

### Experimental datasets and normalization

The analysis starts from two experimentally determined quantities: the rate of release as a function of intracellular calcium concentration and the number of vesicles available for rapid release. The former reveals how calcium accelerates fusion; the latter distinguishes a large release rate due to a large number of vesicles from one due to rapid fusion of individual vesicles. The 20 systems in Figs. 1 and 2 comprise synaptic, sensory and endocrine preparations for which these quantities are available in the published literature [14–31]. The release-rate measurements for these 20 systems span a sufficiently broad range of calcium concentrations to support finite three-parameter fits of Eq. (2). Datasets for which the sign of the curvature was not robust to consolidation in logarithmic calcium bins were not retained for parameter extraction. Two additional preparations, for which the measurements constrain the parameters along one-sided profiles, are discussed below.

Numerical values were taken directly from the original sources where available. Otherwise, data points were manually digitized from the published figures using WebPlotDigitizer. Calcium concentrations were expressed in *µ*M, release rates in vesicles ms^*−*1^, and times in ms. In experiments that detect fusion through an increase in cell-membrane capacitance, the conversion to vesicle number follows the calibration for a single vesicle in the source study. When both the rate and the pool size are expressed in capacitance units, their ratio gives the per-vesicle rate directly. Supplementary Table 1 identifies the experimental sources, the release component analyzed, the unit conversions and the independently determined pool size *N*_ves_ for each preparation. No information about physiological class enters these calculations.

### Determination of intrinsic fusion parameters

Equation (2) contains three parameters for each preparation: the reference release rate *R*_ref_, the barrier height *G*_0_, and the critical calcium bias *f*_crit_ (or, equivalently, the barrier width *n*_0_). With the same reference concentration *C*_ref_ = 0.05 *µ*M for all systems, the fitting function can be written in terms of *x* = ln(*C/C*_ref_ ) and *y* = ln *R*:

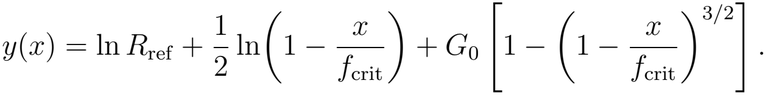

The parameters were obtained by nonlinear least squares in MATLAB. Fitting in logarithmic space gives comparable weight to comparable fractional deviations, so that the fastest release rates do not dominate the fit. For pituitary melanotrophs [29], the availability of individual rate uncertainties allowed fitting in the original rate units, with greater weight given to more precise measurements. Additional fitting information is provided in Supplementary Note 3. The barrier width is obtained as *n*_0_ = 3*G*_0_*/*(2*f*_crit_).

Once the parameters of Eq. (2) have been determined for a given system, normalization by the independently measured pool size gives the per-vesicle reference fusion rate *r*_0_ = *R*_ref_ */N*_ves_. The intrinsic fusion capacity *V* and gain *K* then follow from Eqs. (3) and (4), respectively. Thus the quantities used in the subsequent state-space (Fig. 2) and gain–drive compensation (Fig. 3) analyses are calculated from the release kinetics, not fitted to those analyses. The individual fits and the numerical values of the fitted and derived parameters are provided in Extended Data Fig. 1 and Supplementary Table 1.

### Parameter uncertainty and the intrinsic state space

Uncertainties in fitted parameters are generally correlated because changes in one parameter can partly compensate for changes in another. The uncertainties estimated from the experimental release-rate data were propagated into the state-space coordinates (*f*_crit_, ln *V* ), retaining these correlations (the full parameter covariance) and holding the measured pool sizes fixed. The uncertainty ellipses in Extended Data Fig. 2 have principal semi-axes of one standard deviation.

Profile-likelihood analysis complemented this calculation by examining how far a parameter could vary while the others were refitted. For insulin-secreting cells [24], the measurements yield a best-fit point but do not establish an upper bound on *f*_crit_. For phasic neuromuscular synapses [25] and wild-type adrenal chromaffin cells [34], the measurements establish only one-sided parameter ranges; these two additional systems are shown as pentagrams in Fig. 2. For the developing calyx of Held [28], uncertainties were obtained by refitting the published 95% response limits; for auditory inner hair cells [30], from the variation across cells and the uncertainty in the independently measured short-pulse rate. Additional information is provided in Supplementary Note 3.

The physiological classes in Fig. 2 are assigned from the function of each preparation as described in the original studies. Neither the class labels nor the physiological calcium requirements enter the determination of (*f*_crit_, ln *V* ). Equation (5) singles out the combination ln *V − f*_crit_, the balance between intrinsic fusion capacity and critical calcium drive, which defines the one-dimensional projection in Fig. 2 (right). The orientation of the boundaries is thus prescribed by theory, independently of the physiological classification. Only their intercepts are determined from the gaps between adjacent classes. The two additional systems shown as pentagrams in Fig. 2 were not used to establish these boundaries and therefore provide an independent test of the separation.

### Matched-perturbation tests of gain–drive compensation

Equation (7) relates the change in intrinsic fusion gain to the change in effective calcium drive needed to produce the same release output. For perturbations that leave fusion stoichiometry (the number *N* of molecular complexes required for fusion) unchanged, the predicted drive ratio is simply *K*_*i*_*/K*_*j*_. Comparing relative changes within the same release system eliminates the need for absolute calibration of the local calcium drive, provided the conversion between the measured calcium variable and the effective drive is preserved. The two axes of Fig. 3 are determined independently: the gain ratio is calculated from intrinsic release kinetics, while the corresponding experimental ratio is obtained from separate physiological measurements of calcium requirement or calcium-to-fusion efficiency. Neither the intrinsic fusion parameters nor the theoretical prediction are adjusted to achieve agreement with these measurements. The experimental comparisons are described below, with supporting calculations in Supplementary Note 4.

#### Calyx maturation

For the developing calyx of Held, the fits to the release–calcium curves of Kochubey et al. [17] give *K*_young_*/K*_mature_ = 0.457. In a separate experiment using brief, action-potential-like stimulation, the calcium charge (the integral of the presynaptic calcium current) required to evoke a 2-nA postsynaptic current was 1.97 *±* 0.12 pC at P8–9 and 0.89 *±* 0.09 pC at P12–15 (mean*±*SEM). The nearly unchanged miniature postsynaptic currents support the comparison at approximately equal numbers of released vesicles. As Kochubey et al. demonstrate, the increase in pool size contributes relatively little to the change in calcium requirement because of the steep calcium dependence of release (Supplementary Note 4). The ratio of the measured charges is 0.89*/*1.97 = 0.452.

#### Mover knockdown

Körber et al. [33] measured release kinetics following a reduction in expression of the presynaptic protein Mover. The calcium range covered by the uncaging measurements (their Fig. 8e), in which intracellular calcium is raised by a flash of light, is too narrow to determine all three intrinsic parameters independently, but permits a quantitative comparison of release rates between the two conditions. Accordingly, the rate-law shape was taken from independent measurements for the age-matched P12–15 calyx [17], and only the rate normalizations were fitted over the common calcium range. Wild-type and mismatch-shRNA controls (the latter subjected to the same procedure without reducing Mover expression) had consistent calcium sensitivities and were pooled for this fit. The predicted control-to-knockdown gain ratio *K*_control_*/K*_KD_ = 0.466 varies between 0.438 and 0.495 when other independently determined calyx rate-law shapes are used.

The ratio of calcium charges required for equal fractional release was obtained from the release and calcium-current measurements in Figs. 6 and 7b of Körber et al. For an exponential depletion of the readily releasable pool (RRP) with time constant *τ*, the pulse duration needed to release a fraction *q* of the pool is *t*_*q*_ = *−τ* ln(1 *− q*). The reported time constants of 6.07 ms for wild type and 2.64 ms for knockdown determine the pulse durations required to reach each common fraction. The corresponding calcium charges were obtained by linear interpolation of the measured calcium-charge curves. The charge ratios at 50, 60, 70, 80 and 90% release are 0.440, 0.466, 0.478, 0.487 and 0.509; their mean, 0.476, is plotted in Fig. 3. The unchanged pool size, presynaptic calcium currents and action-potential waveform reported by Körber et al. support this matched comparison.

#### Synaptotagmin-1 R233Q

For the calcium-sensor mutation R233Q in adrenal chromaffin cells [34], the flash-uncaging release-rate curves give a 1.99-fold horizontal shift toward higher calcium concentrations (95% confidence interval: 1.47–2.68). In Eq. (2), such a shift increases *C*_crit_ by the same factor while preserving the curve shape as a function of *C/C*_crit_ and the intrinsic fusion capacity *V* . Equation (5) therefore gives *K*_WT_*/K*_R233Q_ = 1.99. In a separate experiment, calcium was increased slowly while vesicle fusion was monitored by capacitance measurements. In the authors’ kinetic model, the calcium-binding rate is proportional to *C/K*_*D*_, with the unbinding rate held fixed. Thus increasing *K*_*D*_ requires increasing calcium concentration by the same factor to preserve the binding kinetics. For a pure horizontal shift of the release–calcium relation, the weighting function *ρ*(*C*) shifts with the calcium axis, so that rescaling the calcium history by the shift factor also rescales the effective drive by that factor (Supplementary Note 4). The ramp-derived dissociation constants of the fast release sensor, *K*_*D*,WT_ = 11.4 *±* 0.9 *µ*M and *K*_*D*,R233Q_ = 23.3 *±* 1.6 *µ*M (mean*±*SEM), yield an independent estimate of the calcium-rescaling factor, 2.04, against which the predicted ratio of 1.99 is tested in Fig. 3.

#### Otoferlin C2C

For the mutation of the C2C calcium-binding domain of otoferlin in auditory inner hair cells [30], the normalized release–calcium curves (their Fig. 7b) determine the shape of the calcium response, while the maximum release rates measured by calcium uncaging (107 and 67 fF ms^*−*1^ for control and mutant; their Fig. 6) establish its absolute scale. Given the comparable vesicle pool sizes, these measurements yield an intrinsic gain ratio *K*_control_*/K*_C2C_ = 3.00 from Eq. (4).

The independent comparison comes from measurements of release during trains of depolarizing pulses (their Figs. 8f and 11). From these measurements, the authors extracted a coupling coefficient *k*_1_, which quantifies the efficiency with which accumulated calcium charge drives vesicle fusion in their kinetic model. The reported values, *k*_1,control_ = 1062 and *k*_1,C2C_ = 349 C^*−*1^s^*−*1^ (their Table 1), yield an independently determined gain ratio of 3.04, compared with the predicted ratio of 3.00 in Fig. 3. Supporting calculations are provided in Supplementary Note 4.

#### Uncertainties

The vertical whiskers in Fig. 3 represent standard errors for the calyx maturation and R233Q ratios, and the range of calcium-charge ratios over 50–90% pool release for Mover knockdown. For a ratio *z* = *A/B* of independently determined quantities, the standard error was calculated by combining their relative uncertainties in quadrature, *σ*_*z*_ = *z*[(*σ*_*A*_*/A*)^2^ + (*σ*_*B*_*/B*)^2^]^1*/*2^. For the C2C mutation, the uncertainties reported by Michalski et al. [30] characterize the individual coupling coefficients, rather than their ratio, which is therefore plotted without a whisker. Uncertainties in the predicted ratios are discussed in Supplementary Note 4. The shaded band serves as a visual guide, marking deviations of less than 3% from the theoretical prediction, independently of the experimental uncertainties.

### Statistical averaging of calcium input

To test the statistical mechanism underlying the gain–averaging relation in Eq. (9), the optical measurements of Burke et al. [35] were analyzed in terms of the averaging of calcium contributions. The study quantifies both mean presynaptic calcium influx and its trial-to-trial fluctuations, after accounting for detector noise and fluctuations in the number of detected photons. For the bouton calcium signal *X*_Ca_, the measured fluctuations are expressed in terms of 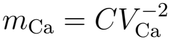, the squared mean divided by the variance, as motivated by Eq. (8). Both the mean calcium input and *m*_Ca_ are normalized to their respective control values. The numerical pairs of normalized means (calcium input, averaging; mean*±*SEM) are conotoxin (0.60 *±* 0.05, 0.57 *±* 0.05; *n* = 7), low extracellular calcium (0.39 *±* 0.05, 0.95 *±* 0.05; *n* = 6), baclofen (0.59 *±* 0.05, 0.94 *±* 0.05; *n* = 6), and dopamine D1 receptor (D1R) activation (0.56 *±* 0.06, 0.18 *±* 0.07; *n* = 6).

For *N*_ch_ independent identical channels, each opening with probability *p*_open_ and contributing calcium input *i*, the mean input is ⟨*X*_Ca_⟩ = *N*_ch_*p*_open_*i* and the variance is *N*_ch_*p*_open_(1 *− p*_open_)*i*^2^. Thus *m*_Ca_ = *N*_ch_*p*_open_*/*(1 *− p*_open_). Reducing the number of available channels decreases averaging in proportion to the mean input; reducing the contribution per opening changes the mean but leaves relative fluctuations unchanged. Writing 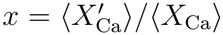, these two cases give *m*′_Ca_/*m*_Ca_ = *x* and 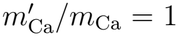, respectively. Reducing the opening probability at fixed channel number and contribution gives

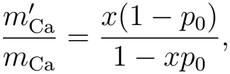

where *p*_0_ = 0.83 is the control opening probability obtained by Burke et al. in their original analysis. The relations plotted in Fig. 4 are thus specified without fitting any additional parameters. The vertical whiskers are two-sided 95% confidence intervals, obtained by multiplying each SEM by the Student-*t* factor for *n −* 1 degrees of freedom. Supplementary Note 5 derives the gain–averaging relation without assuming a particular form of the calcium-input distribution and establishes how fluctuations in calcium input translate into fluctuations in release.

## Data availability

All experimental data analyzed in this study are available in the original publications identified in the Methods and Supplementary Table 1. Fitted parameters and derived quantities are provided in the Supplementary Information.

## Code availability

The analysis uses standard numerical and statistical procedures implemented in MATLAB and described in the Methods and Supplementary Information. The analysis code is available from the author upon reasonable request.

## Acknowledgements

This research was supported by Simons Investigator Award 929737 and National Science Foundation EAGER Award 2232049.

## Author contributions

O.K.D. conceived the study, developed the theory, analyzed the experimental data and wrote the manuscript.

## Additional information

Correspondence and requests for materials should be addressed to Olga K. Dudko.

**Extended Data Fig. 1.**
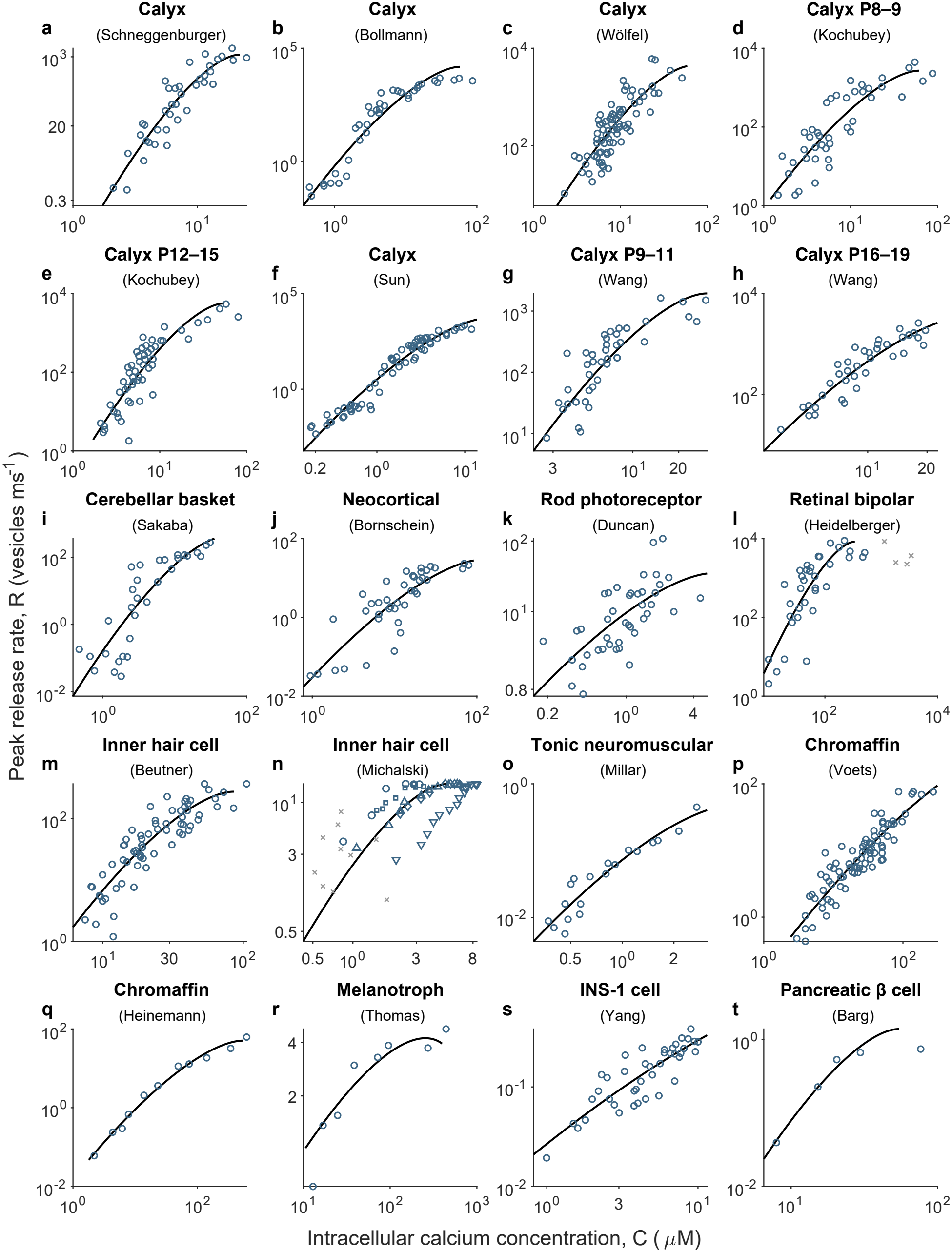
Release kinetics of individual systems. Individual panels show the experimental data and theoretical curves for the 20 systems presented together in Fig. 1a. Experimental sources and data analysis are described in Supplementary Table 1 and Supplementary Note 3. In n, different symbols distinguish the five individual cells. Gray crosses denote measurements outside the calcium ranges used for fitting.

**Extended Data Fig. 2.**
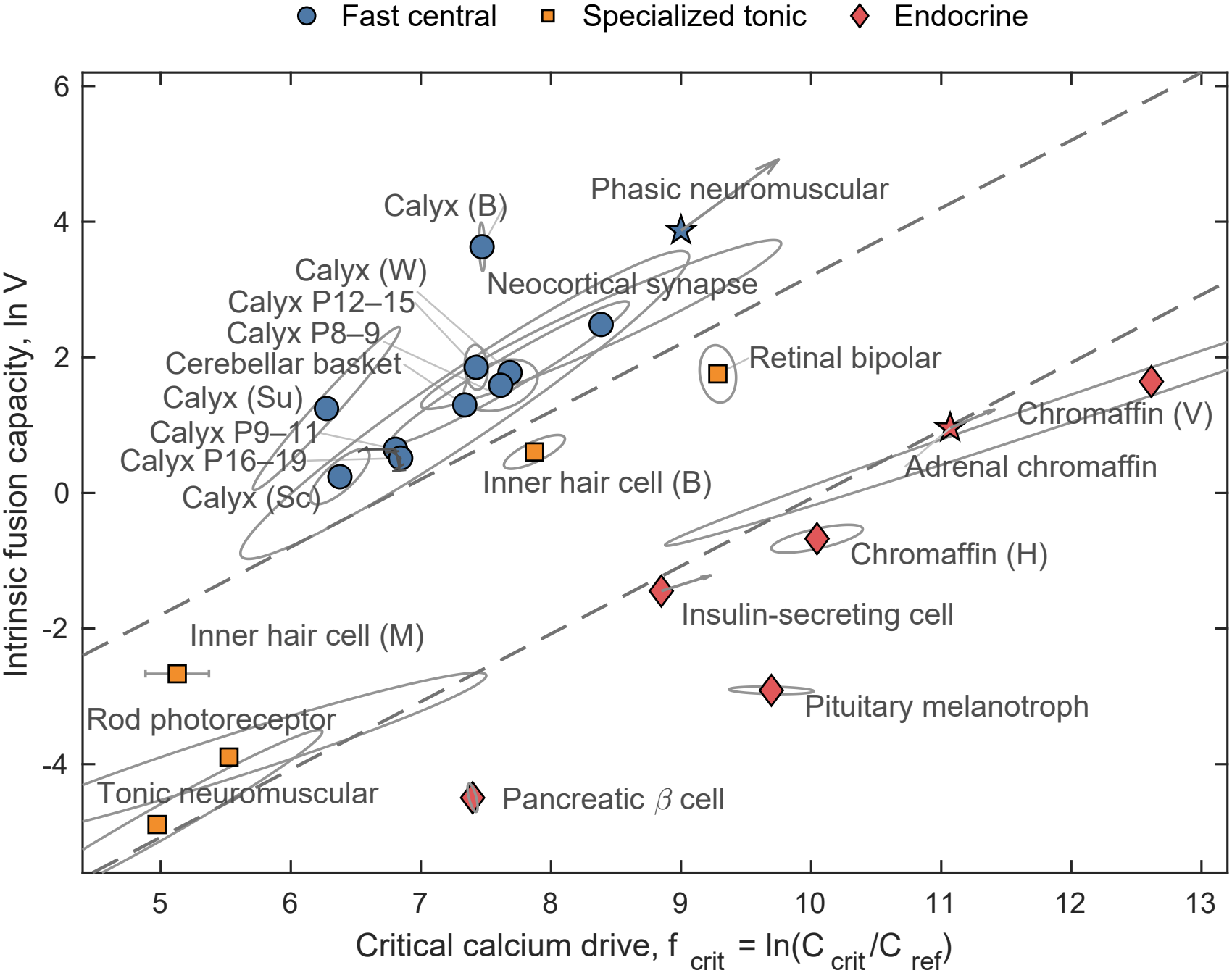
Intrinsic state space with parameter uncertainties. Symbols and dashed separators have the same meaning as in Fig. 2. Gray ellipses have principal semi-axes of one standard deviation, with correlations between fitted parameters retained. For Calyx P9–11 and Calyx P16–19, gray segments with capped endpoints connect the coordinates obtained from the published mean responses and their 95% limits. For Inner hair cell (M), horizontal and vertical bars show the separate uncertainties in *f*_*crit*_ and ln *V* . Arrows indicate directions of profiles open toward larger *f*_*crit*_ for the insulin-secreting cell and the two additional systems shown as pentagrams. See Supplementary Note 3.

## References

[1] del Castillo, J. & Katz, B. Quantal components of the end-plate potential. J. Physiol. 124, 560–573 (1954).

[2] Katz, B. & Miledi, R. The effect of calcium on acetylcholine release from motor nerve terminals. Proc. R. Soc. Lond. B 161, 496–503 (1965).

[3] Douglas, W. W. Stimulus–secretion coupling: the concept and clues from chromaffin and other cells. Br. J. Pharmacol. 34, 451–474 (1968).

[4] Neher, E. & Marty, A. Discrete changes of cell membrane capacitance observed under conditions of enhanced secretion in bovine adrenal chromaffin cells. Proc. Natl Acad. Sci. USA 79, 6712–6716 (1982).

[5] Geppert, M. et al. Synaptotagmin I: a major Ca2+ sensor for transmitter release at a central synapse. Cell 79, 717–727 (1994).

[6] Südhof, T. C. & Rothman, J. E. Membrane fusion: grappling with SNARE and SM proteins. Science 323, 474–477 (2009).

[7] Zhang, Y. & Dudko, O. K. Statistical mechanics of viral entry. Phys. Rev. Lett. 114, 018104 (2015).

[8] Wang, B. & Dudko, O. K. A theory of synaptic transmission. eLife 10, e73585 (2021).

[9] Kurkijärvi, J. Intrinsic fluctuations in a superconducting ring closed with a Josephson junction. Phys. Rev. B 6, 832–835 (1972).

[10] Garg, A. Escape-field distribution for escape from a metastable potential well subject to a steadily increasing bias field. Phys. Rev. B 51, 15592–15595 (1995).

[11] Dudko, O. K., Hummer, G. & Szabo, A. Intrinsic rates and activation free energies from single-molecule pulling experiments. Phys. Rev. Lett. 96, 108101 (2006).

[12] Dudko, O. K. Overcoming the “speed limit” in fusion-mediated biological processes. Low Temp. Phys. 51, 798–803 (2025).

[13] Kramers, H. A. Brownian motion in a field of force and the diffusion model of chemical reactions. Physica 7, 284–304 (1940).

[14] Schneggenburger, R. & Neher, E. Intracellular calcium dependence of transmitter release rates at a fast central synapse. Nature 406, 889–893 (2000).

[15] Bollmann, J. H., Sakmann, B. & Borst, J. G. G. Calcium sensitivity of glutamate release in a calyx-type terminal. Science 289, 953–957 (2000).

[16] Wölfel, M., Lou, X. & Schneggenburger, R. A mechanism intrinsic to the vesicle fusion machinery determines fast and slow transmitter release at a large CNS synapse. J. Neurosci. 27, 3198–3210 (2007).

[17] Kochubey, O., Han, Y. & Schneggenburger, R. Developmental regulation of the intracellular Ca2+ sensitivity of vesicle fusion and Ca2+–secretion coupling at the rat calyx of Held. J. Physiol. 587, 3009–3023 (2009).

[18] Sun, J. et al. A dual-Ca2+-sensor model for neurotransmitter release in a central synapse. Nature 450, 676–682 (2007).

[19] Duncan, G., Rabl, K., Gemp, I., Heidelberger, R. & Thoreson, W. B. Quantitative analysis of synaptic release at the photoreceptor synapse. Biophys. J. 98, 2102–2110 (2010).

[20] Beutner, D., Voets, T., Neher, E. & Moser, T. Calcium dependence of exocytosis and endocytosis at the cochlear inner hair cell afferent synapse. Neuron 29, 681–690 (2001).

[21] Sakaba, T. Two Ca2+-dependent steps controlling synaptic vesicle fusion and replenishment at the cerebellar basket cell terminal. Neuron 57, 406–419 (2008).

[22] Heidelberger, R., Heinemann, C., Neher, E. & Matthews, G. Calcium dependence of the rate of exocytosis in a synaptic terminal. Nature 371, 513–515 (1994).

[23] Voets, T. Dissection of three Ca2+-dependent steps leading to secretion in chromaffin cells from mouse adrenal slices. Neuron 28, 537–545 (2000).

[24] Yang, Y. & Gillis, K. D. A highly Ca2+-sensitive pool of granules is regulated by glucose and protein kinases in insulin-secreting INS-1 cells. J. Gen. Physiol. 124, 641–651 (2004).

[25] Millar, A. G., Zucker, R. S., Ellis-Davies, G. C. R., Charlton, M. P. & Atwood, H. L. Calcium sensitivity of neurotransmitter release differs at phasic and tonic synapses. J. Neurosci. 25, 3113–3125 (2005).

[26] Bornschein, G. et al. The intracellular Ca2+ sensitivity of transmitter release in glutamatergic neocortical boutons. Science 389, 48–52 (2025).

[27] Heinemann, C., Chow, R. H., Neher, E. & Zucker, R. S. Kinetics of the secretory response in bovine chromaffin cells following flash photolysis of caged Ca2+. Biophys. J. 67, 2546–2557 (1994).

[28] Wang, L.-Y., Neher, E. & Taschenberger, H. Synaptic vesicles in mature calyx of Held synapses sense higher nanodomain calcium concentrations during action potential-evoked glutamate release. J. Neurosci. 28, 14450–14458 (2008).

[29] Thomas, P., Wong, J. G., Lee, A. K. & Almers, W. A low affinity Ca2+ receptor controls the final steps in peptide secretion from pituitary melanotrophs. Neuron 11, 93–104 (1993).

[30] Michalski, N. et al. Otoferlin acts as a Ca2+ sensor for vesicle fusion and vesicle pool replenishment at auditory hair cell ribbon synapses. eLife 6, e31013 (2017).

[31] Barg, S. et al. Fast exocytosis with few Ca2+ channels in insulin-secreting mouse pancreatic B cells. Biophys. J. 81, 3308–3323 (2001).

[32] Onsager, L. Reciprocal relations in irreversible processes. I. Phys. Rev. 37, 405–426 (1931).

[33] Körber, C. et al. Modulation of presynaptic release probability by the vertebrate-specific protein Mover. Neuron 87, 521–533 (2015).

[34] Sørensen, J. B., Fernández-Chacón, R., Südhof, T. C. & Neher, E. Examining synaptotagmin 1 function in dense core vesicle exocytosis under direct control of Ca^2+^. J. Gen. Physiol. 122, 265–276 (2003).

[35] Burke, K. J., Jr., Keeshen, C. M. & Bender, K. J. Two forms of synaptic depression produced by differential neuromodulation of presynaptic calcium channels. Neuron 99, 969–984.e7 (2018).

[36] Neef, J. et al. Quantitative optical nanophysiology of Ca^2+^ signaling at inner hair cell active zones. Nat. Commun. 9, 290 (2018).

