## Supplementary Information for "Gain–drive compensation determines release strategies across synaptic and endocrine systems"


Olga K. Dudko


#### Supplementary Note 1. Universal fusion kinetics

**Calcium as a thermodynamic driving force.** The calcium-dependent conformational transition of a SNARE assembly is described as thermal escape over a free-energy barrier. The dependence of an activated rate on a chemical trigger follows the framework developed for membrane fusion and synaptic transmission [7, 8]. Let $n$ denote the dimensionless molecular reaction coordinate, expressed as an effective number of bound calcium ions, and let $g(n; f)$ denote the free energy in units of $k_{\mathrm{B}}T$. With calcium activity represented by its concentration $C$, the change in chemical potential relative to $C_{\mathrm{ref}}$, in units of $k_{\mathrm{B}}T$, is $f = \ln(C/C_{\mathrm{ref}})$. The corresponding change in the landscape is $-fn$:

$$g(n; f) = g(n; 0) - fn. \tag{S1}$$

Increasing calcium therefore favors configurations farther along the reaction coordinate and lowers the barrier to the conformational transition.

**Barrier height and critical drive.** The cubic landscape [11, 8] captures the merger of a metastable minimum and its neighboring barrier. Choosing the origin halfway between the two stationary points at $C_{\mathrm{ref}}$ gives

$$g(n; f) = \frac{3G_0}{2}\frac{n}{n_0} - 2G_0\left(\frac{n}{n_0}\right)^3 - fn, \tag{S2}$$

where $G_0$ is the reference barrier height and $n_0$ is the reference distance from the minimum to the barrier. Setting $\partial g/\partial n = 0$ gives the minimum and the barrier positions,

$$n_{\mathrm{min,barr}} = \mp\frac{n_0}{2}\sqrt{1 - \frac{f}{f_{\mathrm{crit}}}}, \qquad f_{\mathrm{crit}} = \frac{3G_0}{2n_0}. \tag{S3}$$

They merge at $f = f_{\mathrm{crit}}$, corresponding to the calcium concentration $C_{\mathrm{crit}} = C_{\mathrm{ref}}e^{f_{\mathrm{crit}}}$ in Eq. (1) of the main text. Substituting the stationary points into Eq. (S2) gives the residual barrier height at a given calcium concentration:

$$G = g(n_{\mathrm{barr}}; f) - g(n_{\mathrm{min}}; f) = G_0\left(1 - \frac{f}{f_{\mathrm{crit}}}\right)^{3/2}. \tag{S4}$$

Thus the barrier width and height vanish with exponents $1/2$ and $3/2$, respectively. These exponents characterize a nondegenerate saddle-node instability, at which the minimum and barrier merge, and do not depend on the molecular details of the fusion machinery.

**Calcium-dependent molecular transition rate.** For overdamped escape over a barrier [13], the rate is proportional to $\sqrt{g''(n_{\min})|g''(n_{\mathrm{barr}})|}\,e^{-G}$, with the diffusion coefficient along the reaction coordinate taken to be calcium independent. The curvatures of Eq. (S2) have equal magnitudes, $6G_0\sqrt{1-f/f_{\mathrm{crit}}}/n_0^2$. Dividing the rate by its reference value $k(0)$ therefore gives

$$\frac{k(f)}{k(0)} = \left(1-\frac{f}{f_{\mathrm{crit}}}\right)^{1/2} \exp\left\{G_0\left[1-\left(1-\frac{f}{f_{\mathrm{crit}}}\right)^{3/2}\right]\right\}. \tag{S5}$$

The exponential describes the acceleration of the transition as calcium lowers the barrier. The square-root factor accounts for the accompanying change in the curvatures of the minimum and barrier. Equation (S5) is the activated-escape expression on the metastable side of the instability ($f < f_{\mathrm{crit}}$). The saddle-node scaling of the landscape persists near the instability. The Kramers approximation requires a barrier large compared with thermal energy and therefore ceases to apply in the immediate vicinity of the instability. Here, $f_{\mathrm{crit}}$ serves as an intrinsic scale characterizing the molecular landscape, rather than as a calcium bias that physiological release must reach.

**From molecular transitions to the measured release rate.** Consider a rapid increase in calcium concentration to a value $C$ that is then held constant, as in an idealized calcium-uncaging experiment. A release-ready vesicle has $N$ independent SNARE assemblies, each initially awaiting its calcium-sensitive transition. The probability that all $N$ transitions have occurred by time $t$ is $(1-e^{-k(f)t})^N$. Neglecting replenishment during the initial release from the readily releasable pool, the rate for $N_{\mathrm{ves}}$ such vesicles is

$$R(t;C) = N_{\mathrm{ves}} N k(f) e^{-k(f)t}\left(1-e^{-k(f)t}\right)^{N-1}. \tag{S6}$$

The maximum occurs at $t_{\max} = \ln(N)/k(f)$, where $e^{-k(f)t_{\max}} = 1/N$. The peak release rate is therefore

$$R(C) \equiv R(t_{\max};C) = N_{\mathrm{ves}}\phi_N k(f), \qquad \phi_N = \left(1-\frac{1}{N}\right)^{N-1}, \tag{S7}$$

with $\phi_1 = 1$. The factor $\phi_N$ accounts for the requirement that all assemblies complete their transitions before the vesicle can fuse. For a given preparation, this factor is independent of calcium and cancels upon dividing Eq. (S7) by its value at the reference concentration, giving $R(C)/R_{\mathrm{ref}} = k(f)/k(0)$. Substitution of Eq. (S5) then yields Eq. (2) of the main text. The cancellation of $\phi_N$ allows the landscape parameters to be determined from the calcium dependence of the peak release rate without a separate measurement of $N$. The distinction between $N$ and the number of release-ready vesicles $N_{\mathrm{ves}}$ becomes important when relating peak release kinetics to the cumulative release driven by a calcium waveform (Supplementary Note 4).

#### Supplementary Note 2. Intrinsic fusion capacity and gain

**Intrinsic fusion capacity.** The peak release rate per vesicle is $r(C) = R(C)/N_{\mathrm{ves}} = \phi_N k(f)$ [Eq. (S7)]. Normalizing Eq. (2) of the main text by the number of vesicles in the readily releasable pool, $N_{\mathrm{ves}}$, and using $G$ from Eq. (S4) gives

$$r(C) = r_0 e^{G_0}\left(\frac{G}{G_0}\right)^{1/3} e^{-G} = V G^{1/3} e^{-G}, \qquad V = r_0 e^{G_0} G_0^{-1/3}, \tag{S8}$$

where $r_0 = R_{\mathrm{ref}}/N_{\mathrm{ves}}$. This is Eq. (3) of the main text. The factor $G^{1/3}e^{-G}$ is the same for all systems at a given residual barrier $G$. The remaining rate scale $V$ thus quantifies how rapidly the fusion machinery operates when compared at the same barrier height.

**Physical origin of the intrinsic gain.** To identify the kinetic scale for converting calcium input into fusion, it is useful to retain the prefactor of the Kramers rate explicitly. Let $D$ denote the diffusion coefficient along the dimensionless molecular reaction coordinate $n$ of Supplementary Note 1. It sets the rate of thermal motion along this coordinate and has units of inverse time. Using the curvatures of Eq. (S2), the overdamped Kramers expression gives

$$k(f) = \frac{D}{2\pi}\sqrt{g''(n_{\min})|g''(n_{\mathrm{barr}})|}\, e^{-G} = \frac{3DG_0^{2/3}}{\pi n_0^2} G^{1/3} e^{-G}. \tag{S9}$$

The diffusion coefficient here characterizes molecular conformational motion, not diffusion of calcium in the cell. Comparing $r(C) = \phi_N k(f)$ with Eq. (S8) and using $n_0 = 3G_0/(2f_{\mathrm{crit}})$ from Eq. (S3) gives

$$V = \frac{3\phi_N D G_0^{2/3}}{\pi n_0^2} = \frac{4\phi_N D}{3\pi} \frac{f_{\mathrm{crit}}^2}{G_0^{4/3}}. \tag{S10}$$

Thus the combination $\phi_N D$, which sets the molecular kinetic scale entering the peak release rate, is determined by the release kinetics without separately knowing $N$ or $D$.

The natural calcium concentration scale of the landscape is $C_{\mathrm{crit}}$, at which the barrier disappears. The ratio of the molecular kinetic scale $\phi_N D$ to this concentration scale defines the intrinsic fusion gain:

$$K \equiv \frac{\phi_N D}{C_{\mathrm{crit}}} = \frac{3\pi}{4} \frac{V}{C_{\mathrm{crit}}} \frac{G_0^{4/3}}{f_{\mathrm{crit}}^2}, \tag{S11}$$

which is Eq. (4) of the main text. With this normalization, Eq. (S8) becomes

$$r(C) = KC\rho(C), \qquad \rho(C) = \frac{4f_{\mathrm{crit}}^2}{3\pi G_0^{4/3}} \frac{C_{\mathrm{crit}}}{C} G^{1/3} e^{-G}. \tag{S12}$$

The dimensionless function $\rho(C)$ accounts for the nonlinear response of the molecular landscape to calcium. As the calcium concentration increases, the free energy of configurations with larger calcium occupancy $n$ decreases more strongly [Eq. (S1)]. In molecular terms, increasing calcium availability preferentially stabilizes those configurations of the fusion machinery in which more calcium ions are bound. It is determined by the fitted landscape parameters and is not an additional fitting function. The gain $K$ has units of inverse concentration times inverse time, so $C\rho(C)$ is the effective instantaneous calcium input and $KC\rho(C)$ is a rate. At fixed effective input, the rate changes in direct proportion to $K$. The corresponding accumulated input along a calcium waveform is considered in Supplementary Note 4.

**Connection to the intrinsic state space.** The form of $K$ is particularly transparent when the distance from the instability is expressed as $\ln(C_{\mathrm{crit}}/C) = f_{\mathrm{crit}} - f$. Introducing the landscape-shape parameter $\alpha$ and expressing Eq. (S4) in terms of this parameter gives

$$\alpha \equiv \frac{G_0}{f_{\mathrm{crit}}^{3/2}}, \qquad G = \alpha \left[\ln(C_{\mathrm{crit}}/C)\right]^{3/2}. \tag{S13}$$

At a given logarithmic distance from the instability, $\alpha$ sets the remaining barrier. Substituting $C_{\mathrm{crit}} = C_{\mathrm{ref}} e^{f_{\mathrm{crit}}}$ into Eq. (S11) gives Eq. (5) of the main text:

$$K = \frac{3\pi}{4C_{\mathrm{ref}}} V e^{-f_{\mathrm{crit}}} \alpha^{4/3}. \tag{S14}$$

The combination $\ln V - f_{\mathrm{crit}}$ is the logarithm of the capacity–drive factor $V e^{-f_{\mathrm{crit}}}$ and defines lines of unit slope in the intrinsic state space $(f_{\mathrm{crit}}, \ln V)$ of Fig. 2. The factor $\alpha^{4/3}$ supplies the additional dependence on landscape shape needed for the full gain. The theory therefore identifies a diagonal direction in the state space independently of how the biological systems populate it.

The gain $K$ does not depend on the choice of reference concentration. If $C_{\mathrm{ref}}$ is replaced by $C'_{\mathrm{ref}}$, both $f$ and $f_{\mathrm{crit}}$ shift by $-\ln(C'_{\mathrm{ref}}/C_{\mathrm{ref}})$. Their difference, $f_{\mathrm{crit}} - f = \ln(C_{\mathrm{crit}}/C)$, is unchanged. The same landscape has the same $\alpha$ and the same $V$ [Eq. (S8) evaluated at the new reference concentration]. Consequently, $C_{\mathrm{crit}}$, $K$ and $\rho(C)$ are unchanged. Changing the common reference concentration translates the state-space points horizontally by the same amount without changing their relative positions.

#### Supplementary Note 3. Parameter estimation, uncertainty and robustness

The separation of release systems in Fig. 2 occurs along the coordinate $\ln V - f_{\mathrm{crit}}$ predicted by the theory (Supplementary Note 2). The relevant question is therefore how precisely this combination, rather than the individual parameters alone, can be determined. Uncertainties that displace a system predominantly along a band may have little effect on its separation from the other bands. The analysis below accounts for uncertainties in the experimental release measurements, retains the correlations between fitted parameters, and examines how the resulting uncertainties affect the separation of systems along this coordinate.

**Determining the intrinsic parameters from release kinetics.** Let $M$ be the number of experimental rate measurements entering a fit. With $x_i = \ln(C_i/C_{\mathrm{ref}})$, $y_i = \ln R_i$ and $u_i = 1 - x_i/f_{\mathrm{crit}}$, the parameters $\boldsymbol{p} = (\ln R_{\mathrm{ref}}, f_{\mathrm{crit}}, G_0)$ are determined by minimizing

$$S(\boldsymbol{p}) = \sum_{i=1}^{M} [y_i - h(x_i; \boldsymbol{p})]^2, \qquad h(x_i; \boldsymbol{p}) = \ln R_{\mathrm{ref}} + \tfrac{1}{2} \ln u_i + G_0 (1 - u_i^{3/2}). \tag{S15}$$

The fit requires $G_0 > 0$ and $f_{\mathrm{crit}} > \max_i x_i$ so that the barrier exists throughout the measured range. Logarithmic rates (in vesicles $\mathrm{ms}^{-1}$ before taking logarithms) give comparable weight to fractional deviations. Neither the pool size nor the physiological classification is a fit parameter. For measurements reported as rates per vesicle, multiplication by the pool size gives the whole-pool rate. This factor cancels in the calculation of $V$ [Eq. (S8)]. Experimental sources for the pool sizes are listed in Supplementary Table 1, including estimates from separate studies [37, 38, 39, 40].

For most systems, Eq. (S15) was fitted directly to the experimental release-rate measurements. In a few cases, the sampling or presentation of the experimental data motivated adaptations of the fitting procedure, as described below. Only positive calcium concentrations and release rates enter the logarithmic fit. For photoreceptors [19], rates at identical calcium concentrations were averaged before taking logarithms. For adrenal chromaffin cells of Voets [23], the logarithmic calcium range was divided into 12 equally spaced bins. The mean logarithmic concentration and rate in each occupied bin were given equal weight to prevent densely sampled intervals from dominating the fit. For retinal bipolar terminals [22], where the published release-rate constant saturates at high calcium, the fit excludes the four highest-calcium points to focus on the lower-calcium activated regime. The chromaffin-cell fit uses the 11 pooled-average points of Heinemann et al. [27], and the pancreatic beta-cell fit the five nonzero points in Fig. 4c of Barg et al. [31]. The same selections enter the uncertainty calculations.

For pituitary melanotrophs [29], the eight points with reported vertical standard errors in Fig. 8b (four at pH 7.2 and four at pH 6.2) were fitted by minimizing $\sum_i [(R_i - R(C_i))/\sigma_{R_i}]^2$ in the original rate units. The near-zero point without a reported standard error was not included. For the two developmental stages of the calyx studied by Wang et al. [28], overlapping data points in the published scatter plot preclude reliable recovery of the individual measurements by digitization. The fits were therefore performed on the published response curves (Fig. 3B2), with uniform weighting in logarithmic calcium concentration.

**Propagation of correlated parameter uncertainties.** Changes in the fitted parameters can partly compensate for each other while preserving the measured calcium dependence. To retain these correlations, the local covariance of $\boldsymbol{p}$ is calculated from the Jacobian $J_{ij} = \partial h(x_i; \boldsymbol{p})/\partial p_j$ evaluated at the adopted fit. The derivatives of Eq. (S15) are

$$J_{i1} = 1, \qquad J_{i2} = \frac{x_i}{f_{\mathrm{crit}}^2} \left( \frac{1}{2u_i} - \frac{3G_0}{2} \sqrt{u_i} \right), \qquad J_{i3} = 1 - u_i^{3/2}. \tag{S16}$$

For the unweighted logarithmic fits, the local least-squares covariance is

$$\Sigma_{\boldsymbol{p}} = \frac{S(\widehat{\boldsymbol{p}})}{M - 3} (J^{\mathsf{T}} J)^{+}, \tag{S17}$$

where $+$ denotes the pseudoinverse and $\widehat{\boldsymbol{p}}$ the fitted parameters. The factor $S(\widehat{\boldsymbol{p}})/(M - 3)$ estimates the residual variance. The melanotroph covariance is obtained from the weighted rate-space fit.

The coordinates $\boldsymbol{z} = (f_{\mathrm{crit}}, \ln V)$ follow from $\ln V = \ln R_{\mathrm{ref}} - \ln N_{\mathrm{ves}} + G_0 - \frac{1}{3} \ln G_0$ [Eq. (S8)]. Holding $N_{\mathrm{ves}}$ fixed, the transformation of the full covariance is

$$\Sigma_{\boldsymbol{z}} = L \Sigma_{\boldsymbol{p}} L^{\mathsf{T}}, \qquad L = \frac{\partial \boldsymbol{z}}{\partial \boldsymbol{p}} = \begin{pmatrix} 0 & 1 & 0 \\ 1 & 0 & 1 - 1/(3G_0) \end{pmatrix}. \tag{S18}$$

The principal axes of each ellipse in Extended Data Fig. 2 are the eigenvectors of $\Sigma_{\boldsymbol{z}}$, with semi-axis lengths given by the square roots of the corresponding eigenvalues. The orientation of an ellipse is especially informative: a positive correlation between $f_{\mathrm{crit}}$ and $\ln V$ reduces the uncertainty in their difference. In particular, for the theory-selected coordinate $s = \ln V - f_{\mathrm{crit}}$, Eq. (S18) gives

$$\mathrm{Var}(s) = \Sigma_{\boldsymbol{z},11} + \Sigma_{\boldsymbol{z},22} - 2\Sigma_{\boldsymbol{z},12}.$$

The standard deviation perpendicular to the slope-one boundaries is $\sqrt{\mathrm{Var}(s)/2}$. Thus an elongated ellipse need not imply a comparably large uncertainty in the ordering of systems across the bands. This distinction is visible in Extended Data Fig. 2, where several elongated ellipses are oriented approximately along the bands. The ellipses show local one-standard-deviation scales at fixed pool sizes, not joint 68% confidence regions. For the pancreatic beta-cell dataset, the covariance is estimated from five points with two residual degrees of freedom.

**Uncertainty analysis for specific experimental datasets.** For the majority of systems, uncertainties in the state-space coordinates are obtained directly from the covariance of the fitted parameters. The experimental data of Wang et al. and Michalski et al. motivated alternative approaches.

For the two calyx preparations of Wang et al. [28], the published lower and upper 95% response limits were fitted in the same way as the mean-response curve. Extended Data Fig. 2 shows how the uncertainty in the published response curves translates into uncertainty in the state-space location of each preparation. The segments connect the locations obtained from the mean-response curve and the pointwise limits and do not represent joint parameter confidence regions. For the P9–11 and P16–19 calyces, the corresponding ranges of $\ln V - f_{\mathrm{crit}}$ are $[-6.45, -5.91]$ and $[-6.50, -6.17]$, respectively. Both lie on the fast-central side of the theory-oriented boundary.

For control auditory inner hair cells ($Otof^{\mathrm{C2C}/+}$) of Michalski et al. [30], the normalized calcium-response curves for five cells (Fig. 7b) determine the landscape shape. The lower calcium limit for fitting was selected separately for each cell to exclude the low-calcium onset region. The per-vesicle rate scale is obtained independently by normalizing the short-pulse capacitance slope of $0.69 \pm 0.05$ fF ms$^{-1}$ (reported 95% confidence interval) by the functional pool size of approximately 20 fF. The uncertainty in $f_{\mathrm{crit}}$, $0.244$, is the standard error across the five cell fits. The uncertainty in $\ln V$, $(0.05/1.96)/0.69 = 0.037$, reflects the slope uncertainty at fixed landscape shape and pool size. These uncertainties are displayed as separate horizontal and vertical bars.

**Parameter ranges when the curvature is weakly resolved.** For a few preparations, the experimentally accessible calcium range does not fully resolve the curvature of the release-rate dependence. In these cases, local parameter uncertainties are complemented by an analysis of the broader range of parameters compatible with the experimental measurements. The profile of the residual sum of squares is obtained by fixing $f_{\mathrm{crit}}$ at successive values and refitting $\ln R_{\mathrm{ref}}$ and $G_0$. At fixed $f_{\mathrm{crit}}$, Eq. (S15) is linear in the remaining parameters, allowing the profile to be calculated by linear least squares of $y_i - \frac{1}{2} \ln u_i$ against $1 - u_i^{3/2}$. Writing $S_{\mathrm{prof}}(f_{\mathrm{crit}})$ for the minimized residual sum of squares at fixed $f_{\mathrm{crit}}$ and $S_{\min}$ for its minimum, the usual residual-based $F$ criterion for a profile interval at confidence level $\gamma$ is

$$S_{\mathrm{prof}}(f_{\mathrm{crit}}) \leq S_{\min} \left[ 1 + \frac{F_{1,M-3}(\gamma)}{M-3} \right], \tag{S19}$$

where $F_{1,M-3}(\gamma)$ is the $\gamma$ quantile of the $F$ distribution. The confidence level is nominal under the least-squares error model.

In the limit $f_{\mathrm{crit}} \to \infty$ with $n_0 = 3G_0/(2f_{\mathrm{crit}})$ finite, Eq. (S15) approaches $\ln R_{\mathrm{ref}} + n_0 x$. The measured calcium range may therefore resolve the slope of an approximately power-law response without resolving the curvature needed to establish an upper bound on $f_{\mathrm{crit}}$. For the insulin-secreting INS-1 cells [24], an arrow from the adopted fit indicates the open direction rather than a closed ellipse. The 95% profiles for the photoreceptor and Voets chromaffin-cell datasets are also open toward larger $f_{\mathrm{crit}}$. Their ellipses represent local uncertainty around the adopted fits.

Several additional published datasets are potentially relevant to the present analysis, but do not robustly resolve the downward curvature needed to determine the intrinsic fusion parameters. To assess the robustness of the curvature, the logarithmic calcium range was divided into 5, 6, …, 16 equally spaced bins. A quadratic fit to the mean logarithmic concentration and rate in each occupied bin, with equal weight for each bin, provided an estimate of the sign of the curvature. Negative curvature was recovered for 9, 11 and 12 of the 12 binning choices for the photoreceptor [19], Voets chromaffin-cell [23] and INS-1 [24] datasets, respectively. For hippocampal mossy fiber synapses (Fukaya et al. [41]), negative curvature was recovered for one binning choice, whereas for the calyx of Held (Lou et al. [42]) and both cerebellar mossy fiber datasets (capacitance and deconvolution, Eshra et al. [43]), it was recovered for none. These latter datasets were not retained for the present parameter extraction.

Two additional preparations are represented by points on one-sided profiles rather than by finite best fits. For the phasic neuromuscular synapse [25], the joint analysis of peak release rates and temporal responses constrains the lower portion of the profile to approximately $f_{\mathrm{crit}} \gtrsim 9$. The plotted point $(9.0, 3.87)$ represents this lower localization. For wild-type adrenal chromaffin cells [34], the rate profile is based on the 25 open-circle points in Fig. 2a. The plotted point $(11.069, 0.960)$ is the lower endpoint of the nominal $68.3\%$ profile interval. The profile is open toward larger $f_{\mathrm{crit}}$, and higher confidence levels extend to smaller $f_{\mathrm{crit}}$. Neither preparation enters the determination of the class boundaries.

**Robustness of the theory-selected ordering.** Along the direction specified by Eq. (S14), the ranges of $\ln V - f_{\mathrm{crit}}$ for the 20 adopted state-space points are $[-6.330, -3.840]$ for fast central synapses, $[-9.862, -7.268]$ for tonic and sensory synapses, and $[-12.605, -10.295]$ for endocrine cells. The gaps between adjacent classes are 0.938 and 0.433, respectively. The slope-one boundaries in Fig. 2 lie at the midpoints of these gaps (intercepts $-6.799$ and $-10.078$). Only the intercepts reflect the distribution of systems. Neither the slope nor the fitted coordinates were adjusted to maximize separation.

The separation of the adopted points does not imply that every local uncertainty ellipse or global confidence region is contained within its respective band. In particular, the wild-type chromaffin-cell profile endpoint at the nominal 68.3% level does not establish class membership at every confidence level.

The three-band ordering of the 20 adopted points thus emerges from measured fusion kinetics and pool sizes along a direction specified independently by the physics of fusion. The two gaps quantify the separation of the systems, and the propagated uncertainties reveal how well their individual locations are resolved.

#### Supplementary Note 4. Gain–drive compensation and its experimental tests

**From the calcium waveform to the calcium requirement for release.** The peak release rate per vesicle, $r(C)$, is related to the transition rate of an individual molecular assembly by $r(C) = \phi_N k(f)$ [Eq. (S7)]. For a time-dependent calcium concentration $C(t)$, the transition rate is evaluated at the instantaneous concentration, assuming a sufficiently rapid response of the molecular landscape to calcium and effectively irreversible completion on the timescale of release. If $P(t)$ is the probability that an assembly has completed its transition by time $t$, then $\dot{P} = k[f(t)](1 - P)$ with $P(0) = 0$. Using Eq. (S12), the solution is

$$P(t) = 1 - \exp\left[-\frac{K X_{\mathrm{eff}}(t)}{\phi_N}\right], \qquad X_{\mathrm{eff}}(t) = \int_0^t C(t')\rho[C(t')]\,dt'. \tag{S20}$$

The effective drive $X_{\mathrm{eff}}$ (concentration times time) integrates the calcium waveform weighted by the nonlinear response of the fusion machinery. For $N$ independent assemblies, fusion requires all $N$ transitions to be completed. On timescales short compared with replenishment of the readily releasable pool, the fraction of its vesicles that have fused by time $t$ is therefore

$$F(t) = P(t)^N = \left[1 - \exp\left(-\frac{K X_{\mathrm{eff}}(t)}{\phi_N}\right)\right]^N. \tag{S21}$$

This expression is particularly relevant to brief stimuli and rapid depletion of the readily releasable pool. Solving Eq. (S21) for the effective drive $X_q$ required to release a fraction $q$ ($0 < q < 1$) gives

$$K X_q = B_q(N), \qquad B_q(N) = \phi_N[-\ln(1 - q^{1/N})]. \tag{S22}$$

For two conditions $i$ and $j$, taking the ratio at the same released fraction yields Eq. (7) of the main text:

$$\frac{X_{q,j}}{X_{q,i}} = \frac{K_i}{K_j}\frac{B_q(N_j)}{B_q(N_i)}. \tag{S23}$$

When $N_j = N_i$, the unknown completion factor cancels exactly: the gain ratio predicts the ratio of calcium requirements without knowledge of $N$. If $N$ changes, Eq. (S22) specifies the correction. Increasing $N$ from three to four changes $B_q$ by $11\%$ at $q = 0.5$ and by $3\%$ at $q = 0.9$, with potentially larger corrections at small $q$ or for changes involving $N = 1$.

**Connecting the prediction to independent measurements.** The tests in Fig. 3 compare ratios of intrinsic fusion gains, $K_i/K_j$, determined from calcium-uncaging kinetics, with the corresponding ratios of calcium requirements, $X_{q,j}/X_{q,i}$, or their experimental counterparts, determined from independent stimulation protocols. An absolute determination of the effective calcium drive requires both the local calcium waveform experienced by the fusion machinery and its nonlinear response $\rho(C)$. Calcium charge, $Q_{\mathrm{Ca}} = \int_0^t |I_{\mathrm{Ca}}(t')|\, dt'$, with $I_{\mathrm{Ca}}$ the presynaptic calcium current, provides an independent measure of total calcium entry (in coulombs, typically picocoulombs in the calyx experiments), accounting for both its magnitude and duration. Unlike $X_{\mathrm{eff}}$, it does not account explicitly for the local waveform or the nonlinear response. The matched-perturbation approach circumvents the need to reconstruct these quantities when the charge-to-drive conversion is preserved: if $X_{q,i}/Q_i \simeq X_{q,j}/Q_j$, with $Q_i$ and $Q_j$ the charges required for fraction $q$, then $Q_j/Q_i \simeq X_{q,j}/X_{q,i}$. Thus the experimental ratio can be obtained without evaluating $\rho(C)$ or using the fitted gains.

**Developmental maturation of the calyx of Held.** For the P8–9 and P12–15 calyces of Kochubey et al. [17], the release-rate fits and pool normalization give $K_{\mathrm{young}} = 0.1074$ and $K_{\mathrm{mature}} = 0.2350\ \mu\mathrm{M}^{-1}\ \mathrm{ms}^{-1}$ from Eq. (S14). Their ratio predicts a mature-to-young calcium requirement of 0.457. In the independent brief, action-potential-like stimulation experiment (their Fig. 1), the calcium charges required to evoke a 2-nA excitatory postsynaptic current yield $Q_{\mathrm{mature}}/Q_{\mathrm{young}} = 0.89/1.97 = 0.452$ (SEM 0.053). Similar miniature current amplitudes ($42.0 \pm 3.8$ and $40.3 \pm 3.4$ pA) support matching absolute vesicle output rather than released fraction. Kochubey et al. show that, owing to the steep calcium dependence of release, the increase in fast-releasable pool size (1109 to 1767 vesicles) contributes relatively little to the shift in calcium requirement. The tail-current protocol (their Fig. 2) gives a charge ratio of $0.63/0.92 = 0.685$, illustrating the importance of the waveform. Figure 3 uses the brief-current protocol because it more closely approximates physiological stimulation. Interpretation of the charge ratio as an effective-drive ratio remains conditional on the conversion between them, given the developmental changes in channel–vesicle coupling.

**Reduction in Mover expression.** The uncaging data of Körber et al. [33] (their Fig. 8e) resolve changes in rate normalization but span too narrow a calcium range to resolve separate landscape shapes. The common logarithmic shape $h(x; \boldsymbol{p}) - \ln R_{\mathrm{ref}}$ [Eq. (S15)] was fixed using independent P12–15 calyx measurements ($G_0 = 24.8$, $n_0 = 5.01$) [17]. Subtracting this shape from the measured logarithmic rates and averaging over the common calcium interval (1.66–6.63 $\mu$M), after removing duplicate digitization entries, gives the logarithmic normalizations $a_{\mathrm{control}}$ (pooled wild-type and mismatch-shRNA controls) and $a_{\mathrm{KD}}$ (knockdown). With a common shape and comparable pool sizes, Eq. (S14) gives

$$\frac{K_{\mathrm{control}}}{K_{\mathrm{KD}}} \simeq \exp(a_{\mathrm{control}} - a_{\mathrm{KD}}) = 0.466.$$

Using instead the P8–9 calyx shape or those of the two developmental stages in Wang et al. [28] gives ratios of 0.438–0.495, quantifying sensitivity to the chosen shape rather than statistical uncertainty. The difference in fitted normalization between the two control groups was small compared with the scatter of the individual measurements, motivating their pooling. When analyzed separately, the two control groups yield gain ratios of 0.391 and 0.547, bracketing the independently determined physiological ratio of 0.476.

For the physiological comparison, the pulse durations required to release a common fraction $q$ are obtained from the exponential depletion curves (their Fig. 6), $t_q = -\tau \ln(1 - q)$, with $\tau_{\mathrm{control}} = 6.07$ ms and $\tau_{\mathrm{KD}} = 2.64$ ms. Linear interpolation of the measured calcium charges (their Fig. 7b) at these durations gives

| $q$ | 0.50 | 0.60 | 0.70 | 0.80 | 0.90 |
| --- | --- | --- | --- | --- | --- |
| $t_{q,\mathrm{control}}$ (ms) | 4.21 | 5.56 | 7.31 | 9.77 | 13.98 |
| $t_{q,\mathrm{KD}}$ (ms) | 1.83 | 2.42 | 3.18 | 4.25 | 6.08 |
| $Q_{q,\mathrm{KD}}/Q_{q,\mathrm{control}}$ | 0.440 | 0.466 | 0.478 | 0.487 | 0.509 |

Figure 3 displays the mean charge ratio, 0.476, and its range over $q$. Similar pool sizes, presynaptic calcium currents and action-potential waveforms support the relative charge comparison.

**Synaptotagmin-1 R233Q in adrenal chromaffin cells.** The horizontal displacement of the flash-uncaging curves of Sørensen et al. [34] (their Fig. 2a) can be resolved even when the individual landscape curvatures cannot. Over the measured range, a common-slope fit $\ln R = b + \beta \ln C + \delta I_{\mathrm{mut}}$, with $I_{\mathrm{mut}} = 0$ for wild type and 1 for R233Q, gives $\beta = 1.278$ and $\delta = -0.877$. The corresponding calcium-rescaling factor is $s = \exp(-\delta/\beta) = 1.9855$ (approximate 95% confidence interval 1.47–2.68, from the heteroscedasticity-robust regression covariance propagated to $\ln s$). Restricting the fit to the common calcium interval gives 1.74, illustrating the sensitivity to the sampled range.

For a pure horizontal shift $C_{\mathrm{crit},j} = sC_{\mathrm{crit},i}$ with $V$ and $\alpha$ unchanged, Eq. (S13) gives $G_j(sC) = G_i(C)$. Equations (S12) and (S14) then give

$$\rho_j(sC) = \rho_i(C), \qquad K_j = K_i/s, \qquad X_{\mathrm{eff},j}[sC(t)] = s\,X_{\mathrm{eff},i}[C(t)]. \tag{S24}$$

The last equality compares the drives integrated over the same time interval: calcium rescaling changes the effective drive by the same factor, with the nonlinear weighting preserved.

In the independent slow-ramp experiment (their Fig. 3), the authors’ kinetic model has a calcium-binding rate $k_{\mathrm{on}}C = k_{\mathrm{off}}C/K_D$. With the unbinding and final fusion rates held fixed, increasing $K_D$ by a factor $s$ leaves the kinetics invariant if the entire calcium waveform is multiplied by $s$. The fast-pool sensor dissociation constants, $11.4 \pm 0.9$ and $23.3 \pm 1.6$ $\mu$M, therefore yield an independent rescaling estimate of 2.04 (SEM 0.21), compared with 1.99 from the flash data.

**Otoferlin C2C mutation in auditory inner hair cells.** For Michalski et al. [30], the calcium dependence of the normalized peak rates (their Fig. 7b) determines $G_0$ and $f_{\mathrm{crit}}$ but not the absolute rate scale. The mean parameters from individual fits to the five control cells ($Otof^{\mathrm{C2C}/+}$) are $(G_0, f_{\mathrm{crit}}) = (10.96, 5.127)$. For the six mutant cells ($Otof^{\mathrm{C2C/C2C}}$), a common fit to the logarithms of the positive normalized rates at $C \geq 5$ $\mu$M, excluding the scattered low-calcium measurements, gives $(23.848, 6.363)$. The corresponding values of $\alpha$ [Eq. (S13)] are 0.9441 and 1.4858.

The absolute scales are related by the maximum rates measured in global calcium uncaging (their Fig. 6), $107 \pm 23$ and $67 \pm 14$ fF ms$^{-1}$. The function $G^{1/3}e^{-G}$ in Eq. (S8) has its maximum at $G = 1/3$ independently of the intrinsic parameters. Identifying the measured maxima with this peak and using comparable pool sizes gives $V_{\mathrm{control}}/V_{\mathrm{mut}} \simeq 107/67$. Equation (S14) then predicts

$$\frac{K_{\mathrm{control}}}{K_{\mathrm{mut}}} \simeq \frac{107}{67} \left(\frac{0.9441}{1.4858}\right)^{4/3} e^{6.363-5.127} = 3.00. \tag{S25}$$

Identifying the measured maxima with the formal peak extrapolates Eq. (S8) beyond its large-barrier regime, but the numerical peak factor is common to both preparations and cancels in the ratio $V_{\mathrm{control}}/V_{\mathrm{mut}}$. The propagated SEM from the maximum rates is 0.90 at fixed landscape shapes and pool-size ratio. Lower calcium cutoffs of 3, 4, 5, 6, 7, 8 and 9 $\mu$M give gain ratios of 4.93, 3.01, 3.00, 2.12, 1.82, 2.30 and 2.61, respectively. The agreement for 4 and 5 $\mu$M supports the adopted estimate, while the wider range quantifies its sensitivity to data selection.

In the independent train-stimulation experiments (their Figs. 8f and 11), the authors model the transition rate for fusion of the readily releasable pool as $K_1(t) = k_1 \max[Q_{\mathrm{Ca}}(t) - Q_1, 0]$, where $Q_{\mathrm{Ca}}(t)$ is accumulated calcium charge and $Q_1$ is their charge threshold. The calcium-to-fusion coupling coefficient, denoted by $k_1$ in their kinetic model, has values of 1062 and 349 C$^{-1}$ s$^{-1}$ for the control and mutant, respectively (their Table 1), yielding a control-to-mutant efficiency ratio of 3.04. Here C in the units denotes coulombs. Their model distinguishes fusion from replenishment, isolating the effect of the mutation on fusion efficiency. Although the two gain measures differ in definition and units, their relative changes can be compared if the conversion between charge-based and effective calcium inputs is preserved.

**Meaning of the agreement in Fig. 3.** No scale factor between intrinsic and physiological ratios was fitted. The prediction-side sensitivity estimates and uncertainties described above are not uniform confidence intervals and are not plotted as horizontal error bars. The marginal standard deviations of the C2C coupling coefficients from randomized-curve refits do not specify the uncertainty of their ratio, so no vertical whisker is shown for C2C. The $\pm 3\%$ band marks the agreement of the adopted central values, not experimental precision. Across mechanistically distinct perturbations, changes in intrinsic fusion gain inferred from uncaging agree quantitatively with independently determined changes in calcium requirement or calcium-to-fusion efficiency.

#### Supplementary Note 5. Statistical origin of gain–averaging

**From mean drive to statistical averaging.** The same mean calcium input can be assembled from many small contributions or from a few large ones, with different fluctuations. For an ensemble of repeated stimuli, let $X = X_{\mathrm{eff}}$ be the effective calcium drive on an individual trial, with mean $\mu = \langle X \rangle > 0$ and variance $\sigma_X^2 > 0$. The two quantities in Eq. (8) of the main text are

$$m_{\mathrm{eff}} = \frac{\mu^2}{\sigma_X^2}, \qquad a_{\mathrm{eff}} = \frac{\sigma_X^2}{\mu}, \qquad \mu = m_{\mathrm{eff}} a_{\mathrm{eff}}. \tag{S26}$$

For a sum of $M$ independent, identically distributed contributions with mean $u$ and variance $v$, these definitions give $m_{\mathrm{eff}} = Mu^2/v$ and $a_{\mathrm{eff}} = v/u$. Increasing $M$ increases statistical averaging without changing the noise-weighted magnitude of a contribution. More generally, unequal contributions and correlations change both moments, and the nonlinear weighting in Eq. (S20) need not be additive over channels. Equation (S26) remains exact in all these cases, without assuming a particular distribution of $X$ or identifying $m_{\mathrm{eff}}$ with a literal number of channels.

At a mean drive $\mu = X_q$, the drive required for a released fraction $q$ in Eq. (S22), substitution of Eq. (S26) gives

$$K m_{\mathrm{eff}} a_{\mathrm{eff}} = B_q(N), \qquad \frac{m_{\mathrm{eff},j}}{m_{\mathrm{eff},i}} = \frac{K_i}{K_j} \frac{a_{\mathrm{eff},i}}{a_{\mathrm{eff},j}} \frac{B_q(N_j)}{B_q(N_i)}. \tag{S27}$$

These are Eqs. (9) and (10) of the main text. At unchanged $a_{\mathrm{eff}}$ and $N$, increasing intrinsic gain requires fewer effective contributions on average to reach the same release level. Testing this reciprocity requires establishing that the contribution scale and completion factor are unchanged, or determining their changes independently. In particular, an unchanged calcium-delivery apparatus does not by itself guarantee unchanged $a_{\mathrm{eff}}$, because $X$ includes the molecular weighting $\rho(C)$.

**From calcium fluctuations to release fluctuations.** Writing $z = KX$, Eq. (S21) gives the conditional probability of fusion $F(z) = [1 - \exp(-z/\phi_N)]^N$. At the matched drive $z = B_q(N)$, its slope is

$$F_q' = \left. \frac{dF}{dz} \right|_{B_q(N)} = \frac{N}{\phi_N} q^{(N-1)/N} (1 - q^{1/N}). \tag{S28}$$

For small fluctuations about $\mu = X_q$, Taylor expansion gives $F(KX) \simeq q + K F_q' (X - X_q)$. Using Eqs. (S26) and (S27) then yields Eq. (11) of the main text:

$$\mathrm{Var}_X\, F(KX) \simeq (K F_q')^2 \sigma_X^2 = \frac{[B_q(N) F_q']^2}{m_{\mathrm{eff}}} = B_q(N) (F_q')^2 K a_{\mathrm{eff}}. \tag{S29}$$

At fixed $q$ and $N$, the effect of fluctuations in calcium input on release is thus suppressed in inverse proportion to $m_{\mathrm{eff}}$. At fixed $a_{\mathrm{eff}}$ as well, it increases in proportion to $K$. This approximation requires the fluctuations to be small enough that the slope of $F$ is nearly constant over the sampled range of drives. At larger fluctuations, the nonlinear average $\langle F(KX)\rangle$ need not equal $F(K\mu) = q$.

Equation (S29) describes fluctuations transmitted from calcium input, rather than the stochasticity of fusion at a given input. If $Y$ denotes the experimentally observed fraction of fused vesicles, conditioning on $X$ separates these two sources:

$$\operatorname{Var} Y = \operatorname{Var}_X\bigl(\langle Y \mid X\rangle\bigr) + \langle \operatorname{Var}(Y \mid X)\rangle_X . \tag{S30}$$

When $\langle Y \mid X\rangle = F(KX)$, Eq. (S29) gives the first term.

**Experimental signatures of distinct routes to calcium delivery.** The optical fluctuation measurements of Burke et al. [35] provide a test of how the microscopic origin of a calcium signal determines its statistical averaging. Their analysis separates channel-associated fluctuations in action-potential-evoked bouton fluorescence from detector and photon-counting noise. Denote this calcium-input observable by $X_{\mathrm{Ca}}$, distinct from the nonlinear effective drive $X$. Consider $N_{\mathrm{ch}}$ identical, independently operating calcium channels, each supplying a calcium contribution $i$ with probability $p_{\mathrm{open}}$ during an action potential. The number of contributing channels then follows a binomial distribution, giving

$$\begin{aligned}
\langle X_{\mathrm{Ca}}\rangle &= N_{\mathrm{ch}} p_{\mathrm{open}} i, \\
\operatorname{Var} X_{\mathrm{Ca}} &= N_{\mathrm{ch}} p_{\mathrm{open}} (1 - p_{\mathrm{open}}) i^2, \\
m_{\mathrm{Ca}} &= \frac{N_{\mathrm{ch}} p_{\mathrm{open}}}{1 - p_{\mathrm{open}}}, \qquad a_{\mathrm{Ca}} = (1 - p_{\mathrm{open}}) i.
\end{aligned} \tag{S31}$$

Here $i$ is the contribution per opening in the units of the calcium observable, not an instantaneous current. The same expressions apply to effective drive when the effective contributions are additive and identical. For rare openings, $m_{\mathrm{Ca}} \simeq N_{\mathrm{ch}} p_{\mathrm{open}}$ approaches the mean number of openings, and $a_{\mathrm{Ca}} \simeq i$. At high opening probability, reducing that probability increases the relative fluctuations more strongly than removing the same mean number of contributing channels. While this microscopic description makes the statistical quantities concrete, the gain–averaging relation itself follows without assuming any particular statistics of calcium delivery.

Let $x = \langle X'_{\mathrm{Ca}}\rangle / \langle X_{\mathrm{Ca}}\rangle$ denote the mean input relative to control and $p_0$ the control opening probability. Changing one microscopic quantity at a time in Eq. (S31) gives the three curves in Fig. 4b:

$$\frac{m'_{\mathrm{Ca}}}{m_{\mathrm{Ca}}} = \begin{cases}
x, & N_{\mathrm{ch}} \text{ reduced}, \\
1, & i \text{ reduced}, \\
\dfrac{x(1 - p_0)}{1 - x p_0}, & p_{\mathrm{open}} \text{ reduced}.
\end{cases} \tag{S32}$$

The first two predictions have no adjustable parameters. For the third, $p'_{\mathrm{open}} = x p_0$, and Fig. 4 uses $p_0 = 0.83$, the value inferred by Burke et al. from the changes in calcium amplitude and relative fluctuations upon D1R activation (their Fig. S6C and accompanying discussion, 95% confidence interval 0.73–0.93). Thus, all three microscopic routes to reducing calcium input are represented in Fig. 4 within a common statistical framework, without fitting any additional parameters.

The normalized means, SEMs and sample sizes used in Fig. 4 agree with those reported in their Fig. 6L and accompanying text (Methods). The vertical whiskers represent two-sided 95% confidence intervals obtained by multiplying the reported SEMs by the Student-$t$ factors appropriate to the experimental sample sizes, 2.447 for $n = 7$ and 2.571 for $n = 6$. These factors account for the uncertainty in estimating the variance from a finite sample. The baclofen and D1R central averaging ratios (0.94 and 0.18) differ by a factor of 5.2 despite similar mean calcium inputs (0.59 and 0.56 of control). Conotoxin, low extracellular calcium and baclofen also agree with their respective parameter-free curves. Thus, how calcium is delivered, not its mean input alone, determines statistical averaging. These measurements support the statistical mechanism entering Eq. (S27) independently of the fits to fusion kinetics. Matched measurements of intrinsic gain, effective-drive statistics and release fluctuations would test gain–averaging reciprocity and its consequence for release precision [Eq. (S29)].

### References


[7] Zhang, Y. & Dudko, O. K. Statistical mechanics of viral entry. *Phys. Rev. Lett.* **114**, 018104 (2015).

[8] Wang, B. & Dudko, O. K. A theory of synaptic transmission. *eLife* **10**, e73585 (2021).

[11] Dudko, O. K., Hummer, G. & Szabo, A. Intrinsic rates and activation free energies from single-molecule pulling experiments. *Phys. Rev. Lett.* **96**, 108101 (2006).

[13] Kramers, H. A. Brownian motion in a field of force and the diffusion model of chemical reactions. *Physica* **7**, 284–304 (1940).

[17] Kochubey, O., Han, Y. & Schneggenburger, R. Developmental regulation of the intracellular $Ca^{2+}$ sensitivity of vesicle fusion and $Ca^{2+}$–secretion coupling at the rat calyx of Held. *J. Physiol.* **587**, 3009–3023 (2009).

[19] Duncan, G., Rabl, K., Gemp, I., Heidelberger, R. & Thoreson, W. B. Quantitative analysis of synaptic release at the photoreceptor synapse. *Biophys. J.* **98**, 2102–2110 (2010).

[22] Heidelberger, R., Heinemann, C., Neher, E. & Matthews, G. Calcium dependence of the rate of exocytosis in a synaptic terminal. *Nature* **371**, 513–515 (1994).

[23] Voets, T. Dissection of three $Ca^{2+}$-dependent steps leading to secretion in chromaffin cells from mouse adrenal slices. *Neuron* **28**, 537–545 (2000).

[24] Yang, Y. & Gillis, K. D. A highly $Ca^{2+}$-sensitive pool of granules is regulated by glucose and protein kinases in insulin-secreting INS-1 cells. *J. Gen. Physiol.* **124**, 641–651 (2004).

[25] Millar, A. G., Zucker, R. S., Ellis-Davies, G. C. R., Charlton, M. P. & Atwood, H. L. Calcium sensitivity of neurotransmitter release differs at phasic and tonic synapses. *J. Neurosci.* **25**, 3113–3125 (2005).

[27] Heinemann, C., Chow, R. H., Neher, E. & Zucker, R. S. Kinetics of the secretory response in bovine chromaffin cells following flash photolysis of caged $Ca^{2+}$. *Biophys. J.* **67**, 2546–2557 (1994).

[28] Wang, L.-Y., Neher, E. & Taschenberger, H. Synaptic vesicles in mature calyx of Held synapses sense higher nanodomain calcium concentrations during action potential-evoked glutamate release. *J. Neurosci.* **28**, 14450–14458 (2008).

[29] Thomas, P., Wong, J. G., Lee, A. K. & Almers, W. A low affinity $Ca^{2+}$ receptor controls the final steps in peptide secretion from pituitary melanotrophs. *Neuron* **11**, 93–104 (1993).

[30] Michalski, N. *et al.* Otoferlin acts as a $Ca^{2+}$ sensor for vesicle fusion and vesicle pool replenishment at auditory hair cell ribbon synapses. *eLife* **6**, e31013 (2017).

[31] Barg, S. *et al.* Fast exocytosis with few $Ca^{2+}$ channels in insulin-secreting mouse pancreatic B cells. *Biophys. J.* **81**, 3308–3323 (2001).

[33] Körber, C. *et al.* Modulation of presynaptic release probability by the vertebrate-specific protein Mover. *Neuron* **87**, 521–533 (2015).

[34] Sørensen, J. B., Fernández-Chacón, R., Südhof, T. C. & Neher, E. Examining synaptotagmin 1 function in dense core vesicle exocytosis under direct control of $Ca^{2+}$. *J. Gen. Physiol.* **122**, 265–276 (2003).

[35] Burke, K. J., Jr., Keeshen, C. M. & Bender, K. J. Two forms of synaptic depression produced by differential neuromodulation of presynaptic calcium channels. *Neuron* **99**, 969–984.e7 (2018).

[37] von Gersdorff, H., Vardi, E., Matthews, G. & Sterling, P. Evidence that vesicles on the synaptic ribbon of retinal bipolar neurons can be rapidly released. *Neuron* **16**, 1221–1227 (1996).

[38] Moser, T. & Beutner, D. Kinetics of exocytosis and endocytosis at the cochlear inner hair cell afferent synapse of the mouse. *Proc. Natl Acad. Sci. USA* **97**, 883–888 (2000).

[39] Millar, A. G., Bradacs, H., Charlton, M. P. & Atwood, H. L. Inverse relationship between release probability and readily releasable vesicles in depressing and facilitating synapses. *J. Neurosci.* **22**, 9661–9667 (2002).

[40] Moser, T. & Neher, E. Estimation of mean exocytic vesicle capacitance in mouse adrenal chromaffin cells. *Proc. Natl Acad. Sci. USA* **94**, 6735–6740 (1997).

[41] Fukaya, R., Maglione, M., Sigrist, S. J. & Sakaba, T. Rapid $Ca^{2+}$ channel accumulation contributes to cAMP-mediated increase in transmission at hippocampal mossy fiber synapses. *Proc. Natl Acad. Sci. USA* **118**, e2016754118 (2021).

[42] Lou, X., Scheuss, V. & Schneggenburger, R. Allosteric modulation of the presynaptic $Ca^{2+}$ sensor for vesicle fusion. *Nature* **435**, 497–501 (2005).

[43] Eshra, A., Schmidt, H., Eilers, J. & Hallermann, S. Calcium dependence of neurotransmitter release at a high fidelity synapse. *eLife* **10**, e70408 (2021).

### Supplementary Table 1. Intrinsic parameters and experimental sources

**a. Parameters of the release rate versus calcium concentration.** The parameters $G_0$, $n_0$ and $\ln R_{\text{ref}}$ are obtained by fitting Eq. (2) to the experimental data in Fig. 1a of the main text. The vesicle pool sizes $N_{\text{ves}}$ are listed with their experimental sources in part b. The remaining quantities are calculated using Eqs. (1), (3) and (4), as illustrated in Fig. 1b. The coordinates $f_{\text{crit}}$ and $\ln V$ define the intrinsic state space in Fig. 2. Rows follow the panel order of Extended Data Fig. 1. $C_{\text{ref}} = 0.05\,\mu\text{M}$. Logarithms use $R_{\text{ref}}$ in vesicles/ms and $V$ in $\text{ms}^{-1}$. Parameter uncertainties and their propagation into the intrinsic state space are described in Supplementary Note 3 and illustrated in Extended Data Fig. 2.

| Panel | Preparation (source) | $N_{\text{ves}}$ | $G_0$ | $n_0$ | $\ln R_{\text{ref}}$ | $f_{\text{crit}}$ | $\ln V$ | $C_{\text{crit}}$ | $K$ |
|---|---|---:|---:|---:|---:|---:|---:|---:|---:|
| | | | $(k_{\text{B}}T)$ | | | | | $(\mu\text{M})$ | $(\mu\text{M}^{-1}\text{ms}^{-1})$ |
| a | Calyx of Held (Schneggenburger and Neher, 2000) | 1785 | 33.8 | 7.95 | -24.9 | 6.38 | 0.24 | 29.4 | 0.273 |
| b | Calyx of Held (Bollmann et al., 2000) | 810 | 25 | 5.02 | -13.6 | 7.47 | 3.63 | 87.7 | 1.33 |
| c | Calyx of Held (Wölfel et al., 2007) | 1500 | 20.8 | 4.06 | -10.7 | 7.68 | 1.78 | 109 | 0.124 |
| d | Calyx, P8–9 (Kochubey et al., 2009) | 1109 | 20.1 | 3.96 | -10.5 | 7.61 | 1.59 | 101 | 0.107 |
| e | Calyx, P12–15 (Kochubey et al., 2009) | 1767 | 24.8 | 5.01 | -14.4 | 7.43 | 1.85 | 83.9 | 0.235 |
| f | Calyx of Held (Sun et al., 2007) | 3000 | 23.3 | 5.57 | -13 | 6.27 | 1.24 | 26.5 | 0.521 |
| g | Calyx, P9–11 (Wang et al., 2008) | 2050 | 24.8 | 5.48 | -15.5 | 6.80 | 0.64 | 45.1 | 0.156 |
| h | Calyx, P16–19 (Wang et al., 2008) | 4338 | 29.4 | 6.44 | -19.4 | 6.84 | 0.51 | 46.9 | 0.162 |
| i | Cerebellar basket (Sakaba, 2008) | 221 | 20.3 | 4.15 | -12.6 | 7.34 | 1.30 | 76.8 | 0.116 |
| j | Neocortical bouton (Bornschein et al., 2025) | 4.9 | 16.1 | 2.88 | -11.1 | 8.39 | 2.48 | 219 | 0.0746 |
| k | Rod photoreceptor (Duncan et al., 2010) | 3500 | 7.33 | 1.99 | -2.4 | 5.53 | -3.89 | 12.5 | 0.00178 |
| l | Retinal bipolar (Heidelberger et al., 1994) | 2900 | 30.2 | 4.88 | -19.3 | 9.28 | 1.76 | 538 | 0.0277 |
| m | Inner hair cell (Beutner et al., 2001) | 300 | 26.4 | 5.03 | -19 | 7.87 | 0.61 | 131 | 0.0417 |
| n | Inner hair cell (Michalski et al., 2017) | 444 | 11 | 3.21 | -6.73 | 5.13 | -2.67 | 8.43 | 0.0180 |
| o | Tonic neuromuscular (Millar et al., 2005) | 130 | 11.8 | 3.56 | -11 | 4.97 | -4.89 | 7.22 | 0.00267 |
| p | Chromaffin (Voets, 2000) | 146 | 13.9 | 1.65 | -6.41 | 12.61 | 1.64 | $1.51 \times 10^4$ | 0.000170 |
| q | Chromaffin (Heinemann et al., 1994) | 200 | 16.2 | 2.42 | -10.7 | 10.05 | -0.67 | $1.15 \times 10^3$ | 0.000424 |
| r | Pituitary melanotroph (Thomas et al., 1993) | 156 | 8.07 | 1.25 | -5.24 | 9.69 | -2.91 | 811 | 0.0000272 |
| s | INS-1 cell (Yang and Gillis, 2004) | 10 | 9.32 | 1.58 | -7.72 | 8.85 | -1.45 | 348 | 0.000399 |
| t | Pancreatic $\beta$ cell (Barg et al., 2001) | 251 | 26.7 | 5.41 | -24.6 | 7.40 | -4.49 | 81.6 | 0.000470 |

For rates originally expressed per vesicle, the pool-size normalization cancels in the per-vesicle rate. The two additional systems shown as pentagrams in Fig. 2 (phasic neuromuscular synapses and wild-type adrenal chromaffin cells) are discussed in Supplementary Note 3.

### Supplementary Table 1 (continued)

**b. Experimental sources and data conversion.** The table identifies the original measurements used in Fig. 1a, the conversion of the published observables to release rates in vesicles/ms, and the sources of $N_{\text{ves}}$. Dataset-specific fitting procedures are described in Supplementary Note 3.

| Panel | Original data source | Published observable | Conversion | Source of $N_{\text{ves}}$ |
|---|---|---|---|---|
| a | Schneggenburger and Neher (2000), Fig. 3a | Peak release rate (quanta/ms) | None | Fig. 2d, cumulative release plateau |
| b | Bollmann et al. (2000), Fig. 2C | Peak rate per vesicle ($\text{ms}^{-1}$) | $\times N_{\text{ves}}$ | p. 954, cumulative EPSCs |
| c | Wölfel et al. (2007), Fig. 6B | Peak release rate (ves/ms) | None | Methods, fast-pool estimate used in model |
| d | Kochubey et al. (2009), Fig. 5Aa | Peak release rate (ves/ms), P8–9 | None | Fig. 4C, fast-releasable pool |
| e | Kochubey et al. (2009), Fig. 5Aa | Peak release rate (ves/ms), P12–15 | None | Fig. 4C, fast-releasable pool |
| f | Sun et al. (2007), Supplementary Table 2 (Fig. 4e) | WT release rate (ves/ms) | None | Fig. 5, adopted RRP in authors’ model |
| g | Wang et al. (2008), Fig. 3B2 | Peak release rate per vesicle ($\text{ms}^{-1}$) | $\times N_{\text{ves}}$ | Table 1, total RRP |
| h | Wang et al. (2008), Fig. 3B2 | Peak release rate per vesicle ($\text{ms}^{-1}$) | $\times N_{\text{ves}}$ | Table 1, total RRP |
| i | Sakaba (2008), Fig. 3B | Peak flash-release rate per vesicle ($\text{ms}^{-1}$) | $\times N_{\text{ves}}$ | p. 409, flash and train depletion |
| j | Bornschein et al. (2025), Fig. 3E | Peak rate per bouton (ves/ms); $\Delta C$ | None | Fig. 4D and text, bouton RRP |
| k | Duncan et al. (2010), Fig. 4A | Fusion rate ($\text{s}^{-1}$) | $\times N_{\text{ves}}/1000$ | p. 2104, cited total releasable pool |
| l | Heidelberger et al. (1994), Fig. 3a | Exocytotic rate constant ($\text{s}^{-1}$) | $\times N_{\text{ves}}/1000$ | Fig. 1, 77 fF; von Gersdorff et al. (1996), 26.4 aF/vesicle |
| m | Beutner et al. (2001), Fig. 3A | Fast-component rate constant ($\text{s}^{-1}$) | $\times N_{\text{ves}}/1000$ | p. 687, physiological RRP (Moser and Beutner, 2000) |
| n | Michalski et al. (2017), Fig. 7B | Normalized rate, control ($Otof^{\text{C2C/+}}$) | $\times 0.69/(20/444)$ | Figs. 5B2, 8F and text; 45 aF/vesicle |
| o | Millar et al. (2005), Fig. 4A | Peak tonic release rate (ves/s) | $\times 10^{-3}$ | Fig. 4B and text (Millar et al., 2002) |
| p | Voets (2000), Fig. 5B | Fast-component rate constant ($\text{s}^{-1}$) | $\times N_{\text{ves}}/1000$ | Fig. 3A,B, RRP estimated from 333 fF $\times$ 0.57; 1.3 fF/vesicle (Moser and Neher, 1997) |
| q | Heinemann et al. (1994), Fig. 5 | Pooled maximal rate (fF/s); $C$ in M | $C \times 10^{6}$; rate /2500 | p. 2555, 500 fF burst; 2.5 fF/vesicle |
| r | Thomas et al. (1993), Fig. 8b | Initial exocytic rate (pF/s) | 1 fF/vesicle; rate numerically unchanged | Fig. 8a and text, 156 fF; 1 fF/vesicle |
| s | Yang and Gillis (2004), Fig. 2 | Highly Ca-sensitive pool rate constant ($\text{s}^{-1}$) | $\times N_{\text{ves}}/1000$ | p. 643, fast phase; 1.7 fF/granule |
| t | Barg et al. (2001), Fig. 4C | Initial exocytic rate (pF/s) | Rate /1.7 | Fig. 5 and text, 427 fF; 1.7 fF/granule |
